# Temporal Inference of Single-Molecule Emission Enables High-Fidelity Dynamic Super-Resolution Imaging in Living Cells

**DOI:** 10.64898/2026.12.07.771606

**Authors:** Yue Zheng, Hongjia Li, Li Fang, Hao-Cheng Gao, Cheng Bi, Yuxuan Feng, Daniel H. Kim, Conwy Zheng, Qing Deng, Fang Huang

**Author notes:** These authors contributed equally: Yue Zheng, Hongjia Li.

## Abstract

The dynamics and interactions of nanoscale molecular assemblies underlie cell function. Understanding these processes requires high spatial and temporal resolution to resolve their architecture during rapid motion. Single-molecule localization microscopy (SMLM) provides spatial detail but requires sufficient sampling of single-molecule emission patterns within short acquisition windows. Governed by the distinct photophysical properties of the fluorescent probe, these emission patterns overlap in space and time, thereby limiting the achievable resolution and compromising localization fidelity. Here we present TIMEnet, a **T**emporal **I**nference of **M**olecular **E**mission **net**work that translates the photophysical temporal structure of single-molecule fluorescence into spatial constraints for accurate high-density localization and dynamic super-resolution imaging. Combining generalizable inference and multi-candidate outputs, TIMEnet accommodates high emitter densities and heterogeneous imaging conditions while suppressing artifacts and preserving structural fidelity. Achieving ∼15-nm spatial and 2-s temporal resolution, TIMEnet reveals rapid nanoscale dynamics of 50-100-nm endoplasmic reticulum (ER) tubules and quantifies motion of 30-40-nm translocase of the outer mitochondrial membrane (TOM) clusters relative to mitochondria, extending ultrahigh-resolution SMLM to dynamic cellular processes.

## Main

Dynamic organization and interactions of nanoscale molecular assemblies underlie cell function^1–4^. For example, molecular tethers at ER-mitochondria contacts (∼20 nm) exchange within seconds^5, 6^, mitochondria-lysosome contacts (<30 nm) dynamically regulate mitochondrial fission over tens of seconds^7^, and nanoscale actin assemblies (∼70-nm radius) drive endocytic membrane remodeling on similar timescales^8^. Yet collecting sufficient molecular information for faithful reconstruction often takes longer than the timescale of structural changes. Capturing these nanoscale dynamics before they evolve therefore remains a fundamental challenge in live-cell imaging.

Conventional fluorescence microscopy enables molecularly specific imaging in living cells, but its spatial resolution is constrained by the diffraction limit at around 200-250 nm^9–11^. Super-resolution methods, including structured illumination microscopy (SIM)^12^, stimulated emission depletion (STED) microscopy^13^, minimal photon fluxes (MINFLUX) nanoscopy^14^, and single-molecule localization microscopy (SMLM)^15–17^, have extended optical imaging into the nanoscale. SIM is widely used for imaging live-cell dynamics with a spatial resolution of 100-150 nm, but its resolution is insufficient to resolve many ultrastructural features of molecular assemblies. STED and MINFLUX can achieve molecular-scale resolution down to a few nanometers, but their point-scanning nature imposes critical trade-offs among imaging throughput, speed, and signal-to-noise ratio^18^. Enabled by high-precision molecular localization, SMLM pinpoints single fluorescent emitters with a precision of a few nanometers but requires sufficient molecular sampling for faithful reconstruction. Collecting enough localizations within short acquisition windows requires high emitter densities, leading to severe point spread function (PSF) overlap that compromises localization accuracy and structural fidelity.

The temporal photophysics of single-molecule fluorescence offers a means to overcome this limitation. Stochastic transitions between emissive, dark, and bleached states generate temporally structured emission sequences^19–21^. Importantly, these temporal dependencies are governed by molecular photophysics rather than independent frame-to-frame fluctuations^22–26^. While overlapping PSFs obscure individual emitters within a single frame, their characteristic emission kinetics provide additional constraints for recovering molecular positions. Exploiting this underlying temporal structure could therefore enable accurate localization of densely overlapping emitters within short acquisition windows.

Temporal information has enabled several approaches to super-resolution imaging^27–38^. Super-resolution optical fluctuation imaging (SOFI)^27^ and super-resolution radial fluctuations (SRRF)^30, 35^ reconstruct nanoscale structures from fluorescence fluctuations without individual-molecule localization. Bayesian analysis of blinking and bleaching (3B)^29^ models molecular state transitions, while Haar wavelet kernel (HAWK)^32^ analysis exploits temporal fluctuations to suppress high-density localization artifacts. More recently, DECODE^34, 38^ incorporates neighboring-frame information for molecular localization, whereas DBlink^36^ exploits spatiotemporal structural continuity to reconstruct dynamic images from localization maps.

Despite these advances, recovering accurate molecular positions under severe PSF overlap remains a fundamental challenge. Fluctuation-based and structural reconstruction methods do not directly resolve overlapping emitters^27, 30, 35^, while photophysics-based Bayesian inference remains computationally demanding^29^. Although deep-learning methods^33, 34, 37^ such as DECODE incorporate neighboring-frame information and photophysical priors, their limited temporal context and simplified blinking models leave longer-term molecular emission dynamics largely unexploited. Moreover, deep-learning-based localization can introduce systematic biases and reconstruction artifacts that compromise structural fidelity^34, 39–41^, particularly under high emitter densities and heterogeneous live-cell conditions. A critical challenge is therefore to translate experimentally characterized molecular emission kinetics into reliable spatial constraints for high-fidelity imaging within the timescales of cellular dynamics.

Here, we introduce TIMEnet, a photophysics-guided framework that exploits the temporal structure of single-molecule emission for high-fidelity dynamic super-resolution imaging. By characterizing fluorophore blinking kinetics and incorporating their temporal structure into training, TIMEnet resolves densely overlapping emitters through spatiotemporal inference (**Fig. 1a**). Photophysics-matched simulations and experimental temporal-shuffling controls validate the contribution of molecular emission dynamics to localization fidelity. A multi-candidate localization representation further suppresses subpixel localization bias^15, 42^ and reconstruction artifacts (**Fig. 1a, b**). To address the heterogeneity of live-cell imaging, generalized training across diverse photophysical and imaging conditions enables robust inference without dataset-specific retraining (**Fig. 1c**). TIMEnet resolves the rapid ER membrane remodeling with ∼15-nm spatial resolution from 2-s acquisitions and quantifies nanoscale TOM20 cluster motion relative to moving and deforming mitochondrial boundaries.

**Fig. 1.**
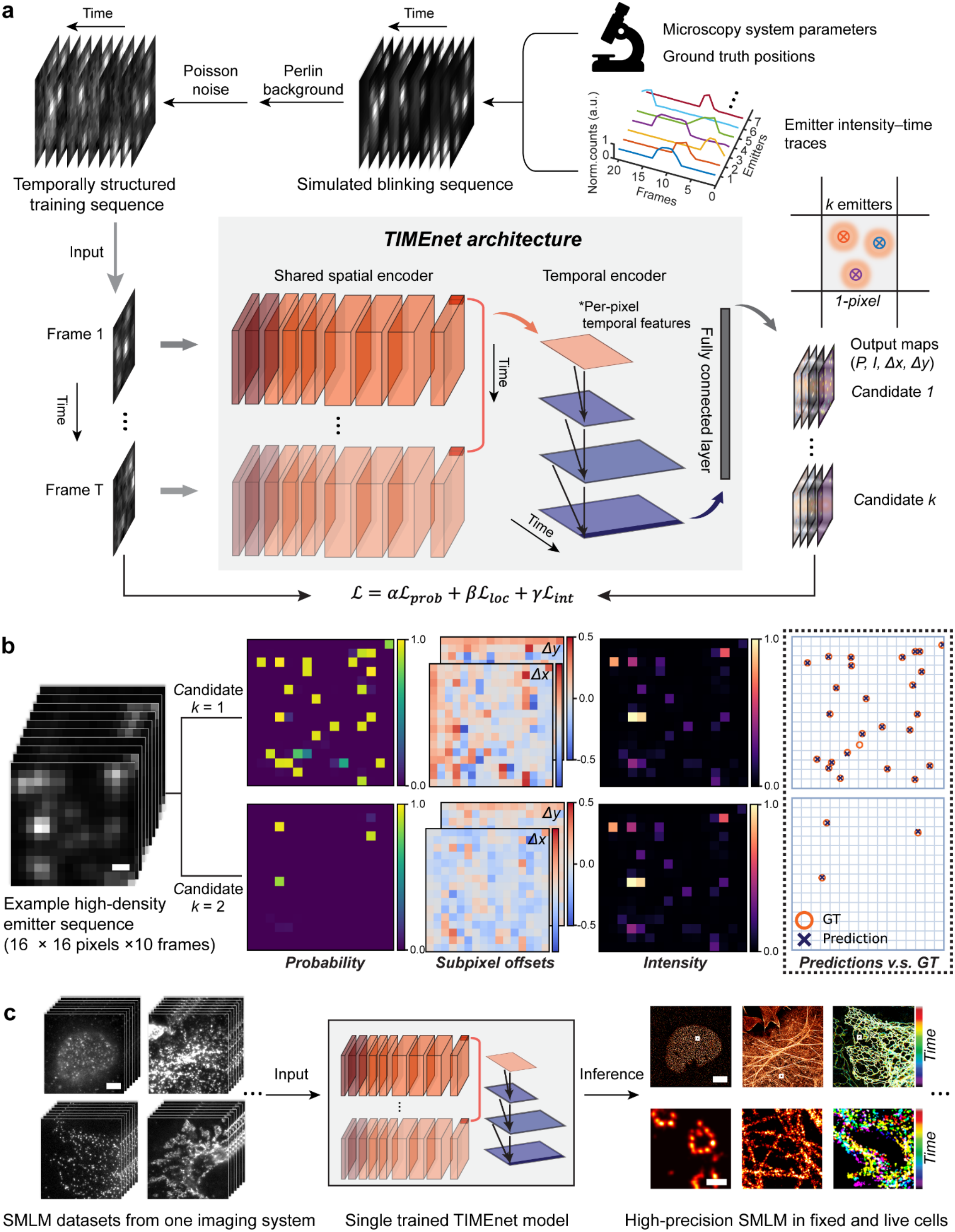
TIMEnet leverages temporal information from emission sequences for high-density SMLM localization. **a, Training-data generation and training process of TIMEnet.** Temporally structured training sequences are simulated from microscopy parameters, ground-truth emitter positions and emitter intensity–time traces, with background and Poisson noise added to mimic experimental data. TIMEnet combines shared spatial encoding with temporal encoding across consecutive frames and predicts up to K candidate localization maps per pixel. **b, Multi-candidate output for same-pixel emitters**. Representative probability, subpixel-offset and intensity maps for the first and second localization candidates from a high-density 16 × 16 pixel × 10 frame sequence. Additional emitters within the same pixel are assigned to higher-order candidate maps and localized independently. Predicted localizations are compared with the corresponding ground-truth positions on the right. **c**, **Generalization of a single trained TIMEnet model**. Fixed- and live-cell SMLM datasets acquired on the same imaging system can be processed using a single trained model to generate high-resolution reconstructions across diverse samples and imaging conditions. Scale bars: 200 nm (**b**), 5 μm (**c (top)**), 100 nm (**c (bottom)**).

## Results

### TIMEnet architecture and design principles

TIMEnet is designed to translate the photophysical temporal structure of single-molecule fluorescence into spatial constraints for accurate localization of severely overlapped PSFs. The architecture comprises three key components: a spatial convolutional neural network (CNN) module that extracts spatial features from individual frames^43^, a temporal CNN module that aggregates these features across frames to capture causal temporal dependencies^44^, and a set of prediction heads that output detection probability, sub-pixel coordinate offset, and normalized intensity for each pixel (**Supplementary Note 4, Supplementary Fig. 4 and Supplementary Table 1**). Specifically, to isolate spatial information from temporal context, the spatial backbone is a ResNet-style convolutional network applied independently, with shared weights, to each frame in the input image sequence. The temporal backbone is a lightweight causal temporal convolutional network (TCN) that aggregates the per-frame spatial features across multiple consecutive frames. Causality is enforced such that the prediction at frame *T* depends only on frames up to and including *T*, allowing TIMEnet to process streaming data without requiring future frames, a prerequisite for real-time, low-latency inference during live-cell acquisition. This temporal aggregation enables TIMEnet to distinguish emitters that are spatially overlapped within individual frames but separable in the temporal domain through their distinct blinking kinetics.

Grid-like, pixelated artifacts in SMLM localization commonly arise from a mismatch between the prior image formation model assumptions and the true underlying model, for example, inaccurate estimation of uneven background^42^ or mismatch between the assumed and actual PSF model^15^. An additional source of such bias arises in pixel-wise deep-learning frameworks that estimate continuous emitter coordinates by regressing subpixel offsets relative to pixel centers. These frameworks typically assign one emitter per pixel^45^, creating an inherently ambiguous regression target when multiple emitters occupy the same pixel at high emitter densities. Under such one-to-many ambiguity, the predicted offset is determined by the optimum of the regression objective rather than by the individual emitter positions. For the commonly used mean-squared-error (MSE) loss, the optimal prediction approaches the mean of the competing subpixel offsets, which tends toward the pixel center and consequently gives rise to grid-like artifacts^34, 41^. To address this, we proposed a multi-candidate output representation in which the prediction heads in TIMEnet are organized into *K* parallel branches (**Fig. 1a-b**), each responsible for one candidate emitter. By allocating *K* independent candidate outputs to each pixel, TIMEnet can represent multiple emitters within the same pixel without collapsing their distinct subpixel coordinates into a single regression target, thereby mitigating the localization bias inherent to single-output regression (**Extended Data Fig 3**).

### Photophysical temporal structure-encoded training data

To quantitatively characterize single-molecule emission dynamics, we first measured fluorophore-specific blinking kinetics across imaging conditions. Despite distinct photophysical properties, most ON-state events of representative SMLM fluorophores, including Alexa Fluor 647 and mEos3.2, lasted no more than 10 frames (**Supplementary Fig. 2 and Supplementary Notes 1**, **3**). Even for PA-JF_549_, a photoactivatable dye with large duty cycle and prolonged emissive states^46^, more than 85% of the measured ON-state events lasted no longer than 10 frames at 4.3 kW cm^-2^ excitation (**Extended Data Fig 1**). We then fitted the measured fluorescence trajectories with a three-state Markov model and used the inferred photophysical parameters to generate temporally structured emitter sequences randomly positioned at subpixel coordinates for TIMEnet training (**Extended Data Fig 2**, **Supplementary Note 2**). Using simulated test datasets with the blinking kinetics of PA-JF_549_ and mEos3.2, we found that the optimal temporal context was closely linked to fluorophore blinking kinetics. PA-JF_549_ (mean blink duration, 9.0 frames) maintained high localization performance over 6–15 frames, whereas mEos3.2 (2.6 frames) performed best with 1–3 frames (**Supplementary Figs. 15 and 16**, **Supplementary Note 6**).

Live-cell SMLM is further complicated by spatially heterogeneous backgrounds, particularly under high-density imaging conditions, where structured cellular fluorescence interferes with emitter localization. To train TIMEnet to distinguish emitter signals from such structured backgrounds, we incorporated both uniform and Perlin backgrounds into the simulated sequences, together with photon-detection noise and microscope-specific parameters including camera pixel size, numerical aperture and wavefront distortions (**Fig. 1a**, **Supplementary Fig. 3**). Each TIMEnet training dataset comprises at least 600,000 simulated sequences exhibiting structured single-molecule blinking dynamics (**Supplementary Note 4**).

**Loss function.** TIMEnet takes a sequence of consecutive frames as input and predicts *k* candidate sets of detection probability, subpixel coordinate offsets and normalized intensity, each represented as a spatial map matching the dimensions of the input frame. The training objective comprises three components: (1) a detection loss that supervises the probability of emitter presence at each candidate; (2) a localization loss that penalizes errors in the sub-pixel coordinates of matched emitters; and (3) an intensity loss that penalizes errors in their normalized intensity (see details in ***Methods***).

Because multiple emitter candidates are predicted at each pixel, correspondence between ground-truth emitters and candidate outputs must be established before the loss can be computed. We therefore use a hybrid assignment strategy that combines a fixed-priority assignment with Hungarian matching for the remaining candidates. The fixed-priority assignment provides a consistent reference candidate, whereas Hungarian matching allows the remaining emitters to be assigned flexibly among otherwise interchangeable candidate outputs, reducing ambiguity in multi-emitter supervision. We further increase the loss contribution of pixels containing multiple emitters to prevent the substantially more abundant single-emitter pixels from dominating optimization and to promote the resolution of within-pixel emitter overlap.

### Generalization

Fluorophores in living cells occupy a highly heterogeneous ensemble of photophysical states. Blinking kinetics, photon yield, background, PSF characteristics and emitter density vary across molecules, space and time. We therefore broadened these distributions during training to achieve a generalized model. The generalized model approached ground-truth parameter-matched performance and outperformed models trained with estimated (e.g., by SMAP^47^), or mismatched parameters (**Fig. 2g**, **Extended Data Fig. 4**, **Supplementary Figs 13**, **14**, **Supplementary Note 5**). Based on this strategy, for a given optical imaging system with fixed parameters such as camera pixel size and numerical aperture, TIMEnet requires only a single generalized model for inference across diverse SMLM datasets, without dataset-specific retraining.

**Fig. 2.**
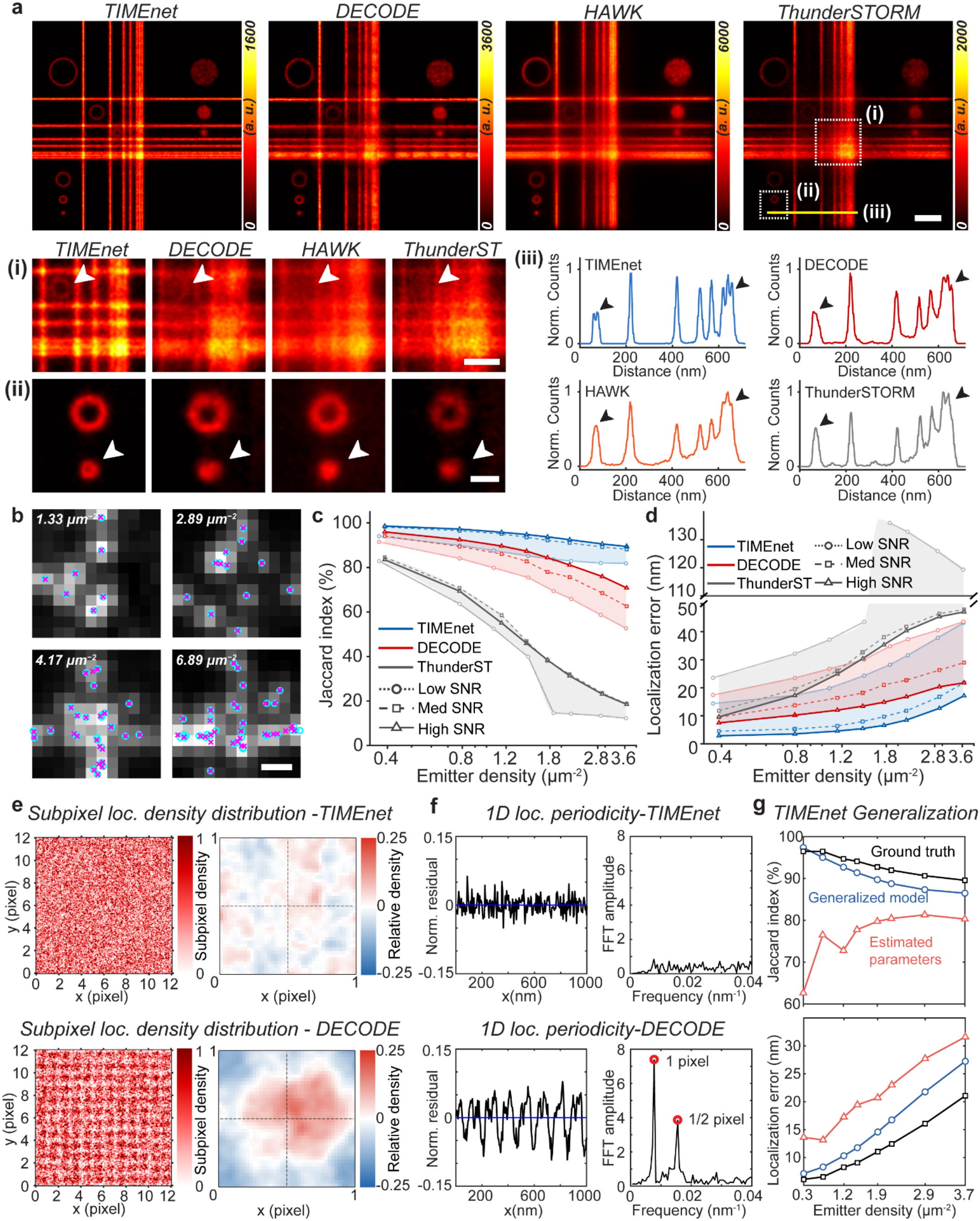
Simulation benchmarks of TIMEnet across high-density conditions. **a.** Reconstructions of simulated SMLM data at 1.87 emitters μm^-2^ with known ground-truth structures using TIMEnet, DECODE, HAWK and ThunderSTORM (ThunderST). Magnified regions **(i)** and **(ii)** highlight densely intersecting lines and closely spaced circular structures (25 nm radius). **(iii)**, Normalized intensity profiles along the yellow line. Arrowheads mark neighboring peaks corresponding to the simulated hollow rings (10 nm radius) and the three parallel lines (20 nm space). **b.** Representative simulated SMLM sequences at emitter densities of 1.33, 2.89, 4.17 and 6.89 emitters μm^-2^, with ground-truth (“o”) and predicted localizations (“×”) overlaid. **c**, Detection performance, quantified by the Jaccard index (JI), for TIMEnet, DECODE and ThunderSTORM as a function of emitter density under low-, medium- and high-SNR conditions. Predicted emitters were considered successfully detected when matched to a ground-truth emitter within 250 nm. HAWK disrupts ground-truth and emitter correspondence, precluding quantitative evaluation. **d**, Localization error for the corresponding matched emitters, calculated as the Euclidean distance between predicted and ground-truth coordinates, across emitter densities and SNR conditions. **e**, Subpixel localization-density analysis for TIMEnet and DECODE using uniformly distributed simulated emitters at the density of 1.87 emitters μm^-2^. Left, localization density maps over a 12×12-pixel region. Right, average within-pixel localization-density maps obtained by aligning and averaging the subpixel distributions from all 144 camera pixels. TIMEnet showed an approximately uniform within-pixel distribution, whereas DECODE exhibited pronounced pixel-center enrichment, indicating stronger subpixel localization bias. **f**, Analysis of one-dimensional localization periodicity in TIMEnet and DECODE reconstructions. Left, normalized residuals of the localization-density projection along the x axis. Right, corresponding Fourier spectra. DECODE shows periodic components at spatial periods of approximately one pixel and one-half pixel, whereas no dominant periodicity is observed for TIMEnet. **g**, TIMEnet spatial generalization performance evaluation. Jaccard index and localization error were evaluated using patterned simulations spanning a range of emitter densities. The ground-truth matched models were trained separately using intensity, background and emitter density distributions identical to each test dataset. The generalized single model was trained with these parameters uniformly sampled over predefined ranges, and the estimated models were trained separately using parameters estimated from each test dataset with SMAP. The detailed experimental design is provided in **Supplementary Note 5**. Scale bars: 200 nm (**a**), 500 nm (**b**), 100 nm (**a(i)**), 50 nm (**a(ii)**).

### Detection and localization accuracy

We benchmarked TIMEnet against three representative high-density localization approaches: conventional method without temporal information (ThunderSTORM^48^ multi-emitter fitting), temporal preprocessing (HAWK), and deep-learning localization incorporating temporal context (DECODE). Detection and localization accuracy were quantified using the Jaccard index (JI) and mean Euclidean distance error, respectively. Performance was assessed over a range of signal-to-noise ratios (SNRs) and emitter densities using simulated line and circle patterns of varying separation and radius (**Supplementary Figs 5-10**). TIMEnet outperformed all benchmarked methods in both detection and localization accuracy across all tested conditions (**Fig. 2a-d**). Notably, even under high emitter densities and strong background, TIMEnet accurately resolved circular structures with a 10-nm radius and densely intersecting lines separated by 20 nm, conditions under which all other methods failed (**Fig. 2a**).

### High-density localization fidelity

To assess the fidelity of TIMEnet localization, we simulated emitters with a spatially uniform random distribution. With increasing emitter density, DECODE developed progressively stronger grid-pattern artifacts, which became prominent at 1.87 emitters µm^-2^ and disrupted the uniform localization distribution. Subpixel analysis traced the DECODE artifact to a strong pixel-center localization bias (**Fig. 2e**). Consistently, the one-dimensional localization-density projection showed pronounced periodic oscillations, with Fourier analysis revealing peaks corresponding to one-pixel (base) and half-pixel (harmonics) periodicities (**Fig. 2f**). In contrast, TIMEnet maintained an approximately uniform subpixel distribution without detectable periodic oscillations across the full tested density range of 0.3–6.9 emitters µm^-2^ (**Figs 2e, f**, **Supplementary Figs. 11-14, 17**).

### High-resolution reconstruction from short acquisitions

We next evaluated TIMEnet on experimental SMLM data. In fixed COS-7 cells, TIMEnet resolved the characteristic double-line organization of Alexa Fluor 647-labeled Rtn4b ER tubules ranging from 50-100 nm in diameter^49–51^ using the first 10,000 frames acquired over 200 s, and the two membrane-associated lines remained clearly distinguishable with only 1,000 frames acquired over 20 s (**Fig. 3a-d**). Consistent with the observations, increasing the temporal sequence length initially improved reconstruction quality in experimental Alexa Fluor 647 data, with diminishing gains at longer windows. We therefore selected 10 frames to balance resolution and computational cost (**Fig. 3e**). Under the substantially higher emitter density of Alexa Fluor 647-phalloidin-labeled F-actin (**Supplementary Video 1**), TIMEnet resolved densely packed filaments using the first 20,000 frames and retained the recognizable fine filament structure with as few as 2,500 frames acquired over 50 s without observable artifacts (**Fig. 3f, g, Extended Data Fig. 5**). Quantitative measurement through FWHM, FRC and decorrelation analyses further demonstrated the robust resolution performance of TIMEnet across both medium- and high-density conditions (**Fig. 3h, Supplementary Figs. 18-23**).

**Fig. 3.**
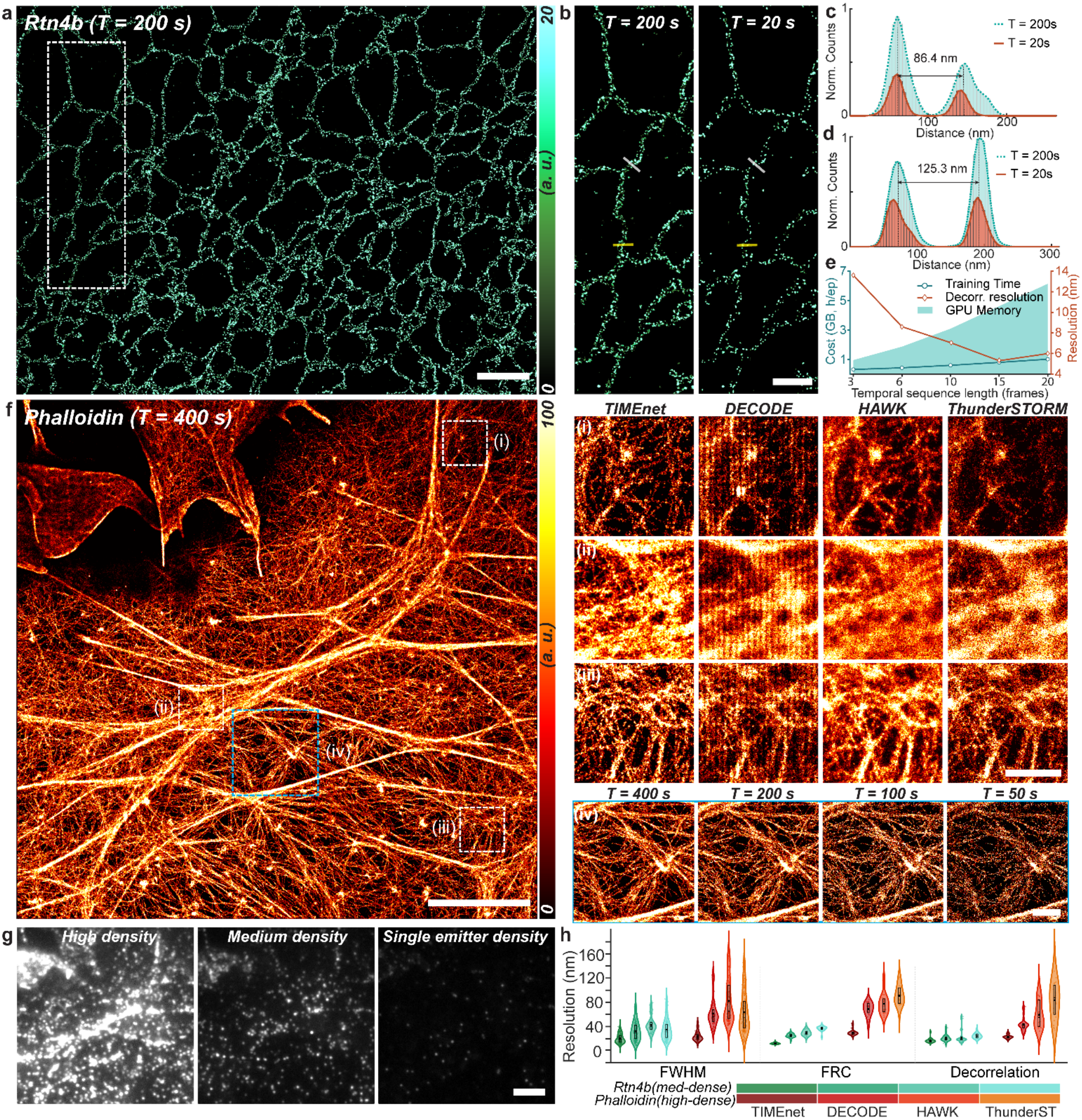
TIMEnet enables high-density SMLM reconstruction from short acquisitions in fixed cells. **a**, TIMEnet reconstruction of fixed-cell dSTORM imaging of Rtn4b-labeled ER in COS-7 cells using Alexa Fluor 647–conjugated immunolabeling, reconstructed from 200 s of acquisition (10,000 frames). **b,** Magnified view of the white dashed region in **a**, reconstructed from 200 s (10,000 frames) and 20 s (1,000 frames) of acquisition. **c, d,** Normalized intensity profiles across two representative double-line ER tubules along the white (**c**) and yellow (**d**) lines in **b**, showing that the two membrane-associated peaks remain resolved with a 20-s acquisition. The inter-peak distances represent apparent tubule widths and include the spatial offset introduced by primary- and secondary-antibody labeling. **e**, Effect of temporal sequence length on TIMEnet performance and computational cost, evaluated using the fixed-cell ER SMLM dataset shown in **a**. Training time, GPU memory usage and decorrelation resolution are shown for different sequence lengths; 10 frames were selected to balance reconstruction quality and computational demand. **f**, TIMEnet reconstruction of dSTORM imaging of Alexa Fluor 647–phalloidin-labeled actin in fixed COS-7 cells, using 400 s of acquisition (20,000 frames). Magnified views of regions **(i)–(iii)** are shown for reconstructions obtained with TIMEnet, DECODE, HAWK and ThunderSTORM. Region **(iv)** is shown for TIMEnet reconstructions using acquisition times of 400 s (first 20,000 frames), 200 s (first 10,000 frames), 100 s (first 5,000 frames) and 50 s (first 2,500 frames). **g**, Representative raw camera frames from the actin dataset in **f**, which contained 160,000 frames in total. Frames 40, 18,000 and 158,011 illustrate high-, medium- and single-emitter-density conditions, respectively, as emitter density decreased during photobleaching. The first 20,000 frames were used for the high-density localization benchmark. **h**, Quantitative comparison of spatial resolution for medium-density Rtn4b-labeled ER and high-density phalloidin-labeled actin reconstructions obtained with TIMEnet, DECODE, HAWK and ThunderSTORM. FWHM analysis yielded median resolutions of 18.2, 30.0, 39.6 and 31.3 nm for ER (n = 155, 180, 96 and 185 measurements, respectively), and 21.7, 56.4, 65.3 and 54.5 nm for actin (n = 61, 80, 125 and 187 measurements, respectively), for TIMEnet, DECODE, HAWK and ThunderSTORM. For ER, FRC resolutions were 12.0 ± 1.2, 25.0 ± 3.1, 29.5 ± 4.2 and 36.8 ± 3.8 nm, and decorrelation resolutions were 16.8 ± 3.6, 20.8 ± 5.2, 22.4 ± 11.1 and 24.5 ± 4.0 nm, respectively (n = 25 subregions per method). For actin, FRC resolutions were 30.2 ± 4.9, 68.3 ± 11.3, 77.4 ± 16.4 and 91.0 ± 15.9 nm, and decorrelation resolutions were 23.3 ± 3.2, 43.4 ± 10.9, 59.5 ± 22.0 and 83.7 ± 30.7 nm, respectively (mean ± s.d., n = 25 subregions per method). Violin plots show the distributions of individual measurements, with boxes indicating the interquartile range, horizontal lines the median and black circles the mean. Scale bars: 1 μm (**a**), 500 nm (**b**, **f(i-iv)**), 5 μm (**f**, **g**).

### Temporal emission information improves localization precision and accuracy

To experimentally assess the contribution of temporal information, we tested TIMEnet using the well-defined nanoscale architecture of the nuclear pore complex (NPC)^52^. Dual-color imaging of Nup96-SNAP-AF647 and WGA-CF568 resolved individual NPCs with the expected ring-like geometry and structural dimensions, providing an experimental benchmark for localization precision and accuracy (**Fig. 4a-c**). We reconstructed the same acquired frames either in their original temporal order or after randomizing frame order within successive 1,000-frame blocks. Temporal shuffling disrupted single-molecule emission continuity and visibly degraded NPC reconstruction quality (**Fig. 4d-g**), with the average FWHM of individual Nup96 clusters diffusing from ∼15.6 nm to ∼27.0 nm after shuffling (**Supplementary Fig. 24**), supporting that TIMEnet improves localization by exploiting temporal dependencies within molecular emission sequences rather than spatial information alone.

**Fig. 4.**
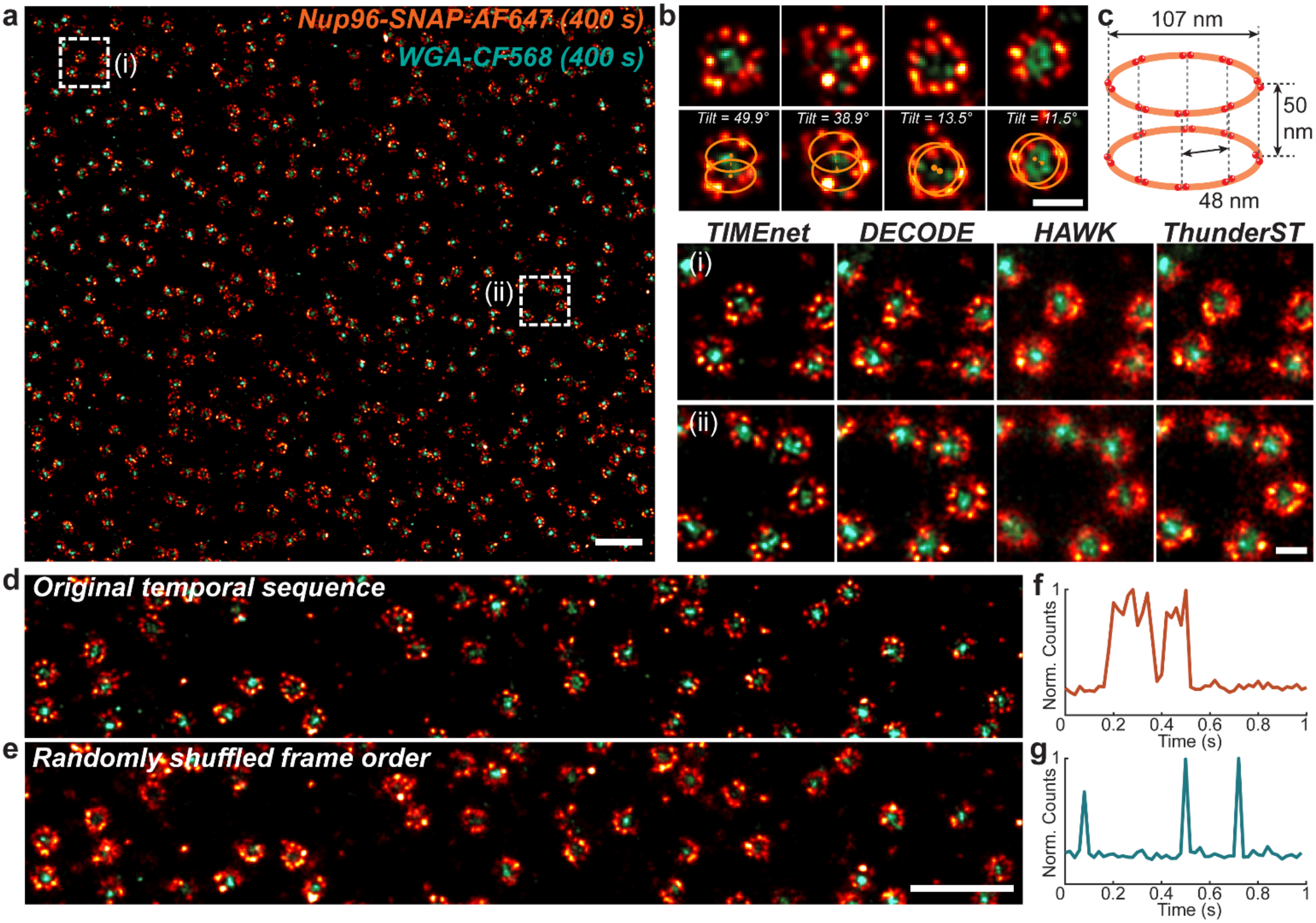
Temporal emission sequences improve TIMEnet localization accuracy in dual-color SMLM imaging on the nuclear pore complex (NPC). **a**, TIMEnet reconstruction of dual-color dSTORM imaging of Nup96-SNAP labeled with BG-AF647 (red) and WGA-CF568 (green) in fixed U2-OS cells, using 400 s of acquisition (20,000 frames) for each color channel. Dashed boxes indicate regions (i) and (ii) used for magnified comparisons. **b**, Representative individual NPCs reconstructed by TIMEnet (top), together with orientation-fitting results based on the NPC geometric model shown in **c**. **c**, Schematic representation of the NPC geometry used for orientation fitting, based on previously reported Nup96 dimensions, with a ring diameter of 107 nm, an axial separation of 50 nm and an in-plane spacing of 48 nm between neighboring subunits. **d**, TIMEnet reconstruction of the dual-color NPC dataset using the original time-ordered acquisition sequence. **e**, TIMEnet reconstruction of the same dataset after randomly shuffling the frame order within successive 1,000-frame blocks, thereby disrupting the temporal emission sequence while preserving the underlying spatial information and overall photon statistics. **f**, **g**, Representative normalized intensity–time traces of isolated single-molecule PSFs from the time-ordered (**f**) and shuffled (**g**) datasets, respectively. Scale bars: 500 nm (**a**, **e**), 100 nm (**b**, **a(i)(ii)**).

### TIMEnet resolves rapid nanoscale ER dynamics in living cells

ER morphology and dynamics are tightly coupled with essential cellular functions and disease-associated phenotypes^53^. However, the ER forms a highly interconnected nanoscale network that undergoes rapid remodeling, making high-resolution live-cell imaging particularly challenging^54^. To challenge TIMEnet in live-cell SMLM, we first labeled two ER membrane proteins, Rtn4b and Sec61β with PA-JF_549_, whose high brightness and large duty cycle^46^ generate prolonged emission from rapidly moving molecules. Such emission increases PSF overlap in conventional PALM, whereas TIMEnet recovers emitter positions throughout the temporal sequence, allowing molecular motion to provide additional spatial sampling (**Supplementary Fig. 25**, **Supplementary Note 7**, **Supplementary Video 2**). This allowed nanoscale ER reconstruction of Rtn4b from only 500 frames acquired over 10 s (**Fig. 5a**). Individual tubules were resolved as two lines separated by approximately 50-100 nm, consistent with ER tubule dimensions and the narrower morphology associated with Rtn4 expression^55^ (**Fig. 5b-d**). Short acquisition windows enabled time-resolved imaging, with 15-s intervals capturing large-scale remodeling and 4-s intervals resolving finer local structural changes (**Fig. 5e, f, Supplementary Video 3**). Unlike Rtn4, which forms sparsely distributed oligomeric clusters preferentially enriched in highly curved tubules^50, 51^, Sec61β is broadly distributed across ER sheets and tubules, providing sufficient molecular sampling. TIMEnet therefore reconstructed continuous Sec61β-labeled ER structures from only 100 frames (2 s acquisition), with a FWHM of ∼15 nm (**Extended Data Fig. 6**). Rapid ER remodeling can bias FRC estimates, we therefore independently assessed live-cell FRC measurement using PA-JF_549_-HaloTag–paxillin in MEFs, where paxillin becomes relatively immobile over short timescales when forming focal adhesions^17^, enabling a valid FRC analysis of 20-s acquisitions with ∼14 nm spatial resolution, consistent with the ER FWHM measurements (**Extended Data Fig. 7**).

**Fig. 5.**
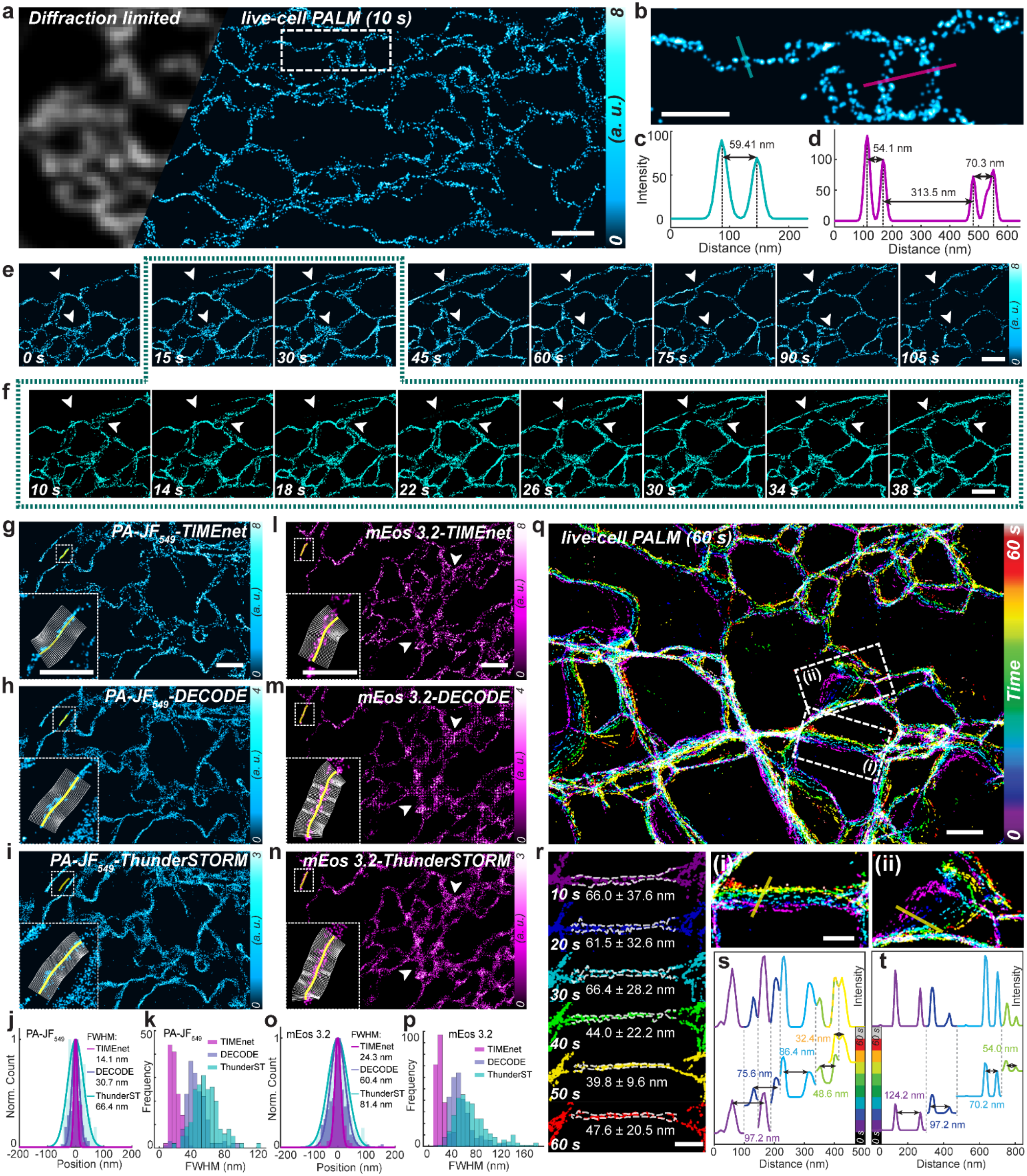
TIMEnet resolves nanoscale ER dynamics in high-density live-cell PALM. **a**, Diffraction-limited image and TIMEnet live-cell PALM reconstruction of Rtn4b in COS-7 cells labeled with PA-JF_549_-HaloTag ligand, using a 10-s acquisition (500 frames). **b,** Magnified view of the white dashed region in **a**. **c, d**, Intensity profiles along the cyan (**c**) and the magenta (**d**) lines indicated in **b**, respectively. **e, f,** Time-lapse TIMEnet reconstructions of Rtn4b dynamics at temporal intervals of 15 s (**e**) and 4 s (**f**). Arrowheads highlight representative changes in ER morphology over time. **g–i**, Representative 10-s live-cell PALM reconstructions of PA-JF_549_-labeled Rtn4b obtained with TIMEnet (**g**), DECODE (**h**) and ThunderSTORM (**i**). Insets show zoom-ins of representative tubule structures used for FWHM analysis. Yellow lines follow the selected tubules, and 300 × 10-nm regions centered along each line were used to collect localizations for profile analysis. **j**, Averaged cross-sectional localization profiles from all analyzed Rtn4b tubule regions in **g–i**. Localization counts were binned at 10-nm intervals and averaged across profiles for each method. Gaussian fits yielded FWHM values of 14.1, 30.7 and 66.4 nm for TIMEnet, DECODE and ThunderSTORM, respectively. Error bars representing the variability across individual profiles are omitted here for clarity and are shown in **Supplementary** Fig 27. **k**, Distribution of fitted FWHM values obtained from randomly selected ER tubule regions reconstructed with TIMEnet (n = 130, median = 17.60 nm), DECODE (n = 178, median = 44.77 nm) and ThunderSTORM (n = 212, median = 56.62 nm). **l–n,** Representative 10-s live-cell PALM reconstructions of calnexin–mEos3.2 in COS-7 cells obtained with TIMEnet (**l**), DECODE (**m**) and ThunderSTORM (**n**), with representative tubules selected for width analysis as in **g–i**. **o**, Corresponding analysis for calnexin–mEos3.2 in l–n, yielding FWHM values of 24.3, 60.4 and 81.4 nm, respectively. **p**, Distribution of fitted FWHM values for calnexin–mEos3.2 reconstructions obtained with TIMEnet (n = 231, median = 18.30 nm), DECODE (n = 297, median = 49.43 nm) and ThunderSTORM (n = 319, median = 66.51 nm). **q**, TIMEnet reconstruction of Rtn4b dynamics over 60 s, with each localization color-coded according to its detection time. Dashed boxes indicate regions **i** and **ii** analyzed in **r–t**. **r,** Temporal decomposition of region **q(i)** into consecutive 10-s intervals according to the color scale in **q**. Each image contains localizations detected within the indicated interval. White dashed curves trace the two spatially resolved ER membrane lines, with their mean separation reporting dynamic changes in ER tubule width over time. **s, t**, Intensity line profiles across the yellow lines in **q(i)** (**s**) and **q(ii)** (**t**) measured from the reconstructed images. Profiles are color-coded by detection time according to **q**, revealing time-dependent shifts in the two resolved membrane peaks over the 60-s observation period. Scale bars: 1 μm (**a**, **e**, **f**, **g**, **l**, **q**), 500 nm (**b**, **g(inset)**, **l(inset)**, **q(i)**, **r**).

We next challenged TIMEnet with calnexin-mEos3.2, a commonly used photoconvertible PALM probe with substantially lower photon budget (**Supplementary Fig. 26**)^56^. TIMEnet retained the highly resolved structural features of ER despite the reduced SNR, whereas reconstructions obtained using conventional approaches showed grid-pattern artifacts and broader structural profiles (**Fig. 5g-p**, **Supplementary Fig. 27**, **Supplementary Video 3**). To investigate live-cell ER dynamics, we temporally color-coded TIMEnet reconstruction by assigning each Rtn4b localization a color according to its detection time over 60 s (**Fig. 5q**). Intensity line scans showing the two resolved Rtn4b peaks appeared as temporally matched pairs, supporting their assignment to the two sides of individual ER tubules rather than motion-induced duplication (**Fig. 5s, t**). We therefore decomposed the localizations in region **Fig. 5q(i)** into consecutive 10-s intervals according to their detection times, with two distinct lines remaining resolved within each interval. The two lines were separated and independently fitted, allowing their mean separation to be quantified over time as a measure of ER tubule width (**Fig. 5r, Supplementary Figs. 28 and 29**).

### TIMEnet quantifies TOM nanocluster motion relative to dynamic mitochondria

The TOM complex mediates the import of nearly all nuclear-encoded mitochondrial proteins, making its nanoscale organization highly relevant to mitochondrial function^57, 58^. Yet individual TOM complexes remain difficult to resolve in living mitochondria. Their nanoscale size and dense packing are compounded by rapid mitochondrial motion and remodeling. Previous structural studies in fixed mitochondria have shown that TOM complexes form nanoscale clusters across mammalian cells^59, 60^. Consistently, 15-s TIMEnet reconstructions of live-cell TOM20 displayed pronounced punctate organization along the mitochondrial membrane, whereas other methods produced sparser and more diffuse reconstructions (**Fig. 6a**, **Extended Data Figs. 8 and 9**).

**Fig. 6.**
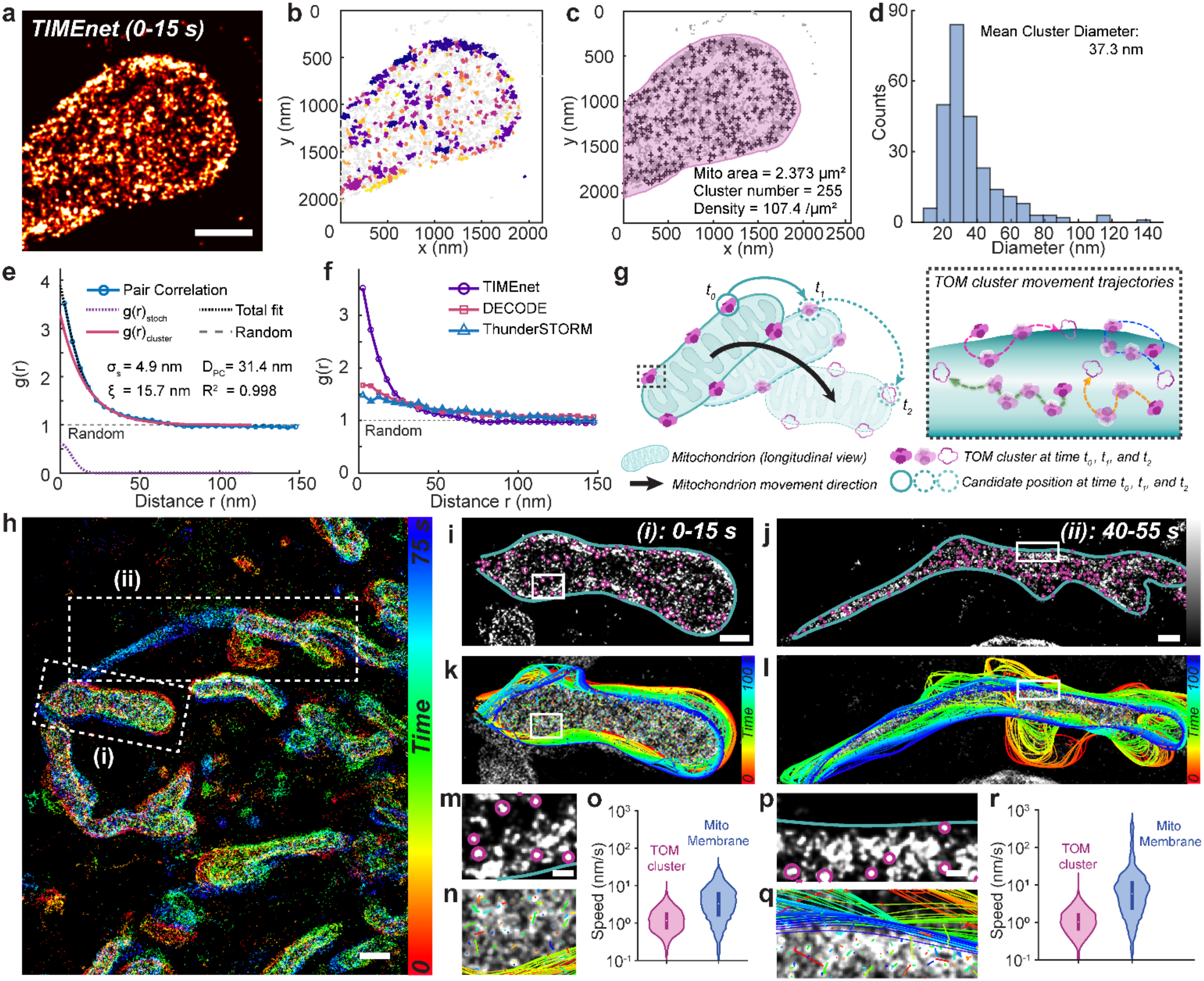
TIMEnet resolves nanoscale TOM20 organization and membrane-relative cluster dynamics on moving mitochondria. **a**, TIMEnet reconstruction of live-cell PALM imaging of TOM20 in COS-7 cells labeled with PA-JF_549_-SNAP-Tag ligand, using localizations acquired over 0–15 s. **b**, DBSCAN identification of TOM20 clusters from the localizations in **a** (ε = 15 nm; minPts = 10). Colors indicate individual detected clusters. **c**, Quantification of TOM20 cluster density within an expert-defined mitochondrial mask. **d**, Distribution of TOM20 cluster diameters, defined as the 95th percentile of all pairwise localization distances within each detected cluster, with a mean diameter of 37.3 nm. **e**, Spatial pair-correlation analysis of TOM20 localizations reconstructed by TIMEnet within a 1 um^2^ region fully confined to the mitochondrion in **a**. PC-PALM fitting separates the measured *g(r)* into stochastic repeated-localization, *g(r)_stoch_*, and protein-clustering, *g(r)_cluster_*, components, yielding an effective localization uncertainty of σ_s_ = 4.9 nm, clustering correlation length ξ = 15.7 nm and a PCF-derived cluster diameter D_PC_ = 2ξ = 31.4 nm (R^2^ = 0.998). The dashed line denotes the random-distribution baseline, *g(r)* = 1. **f**, Pair-correlation comparison of TOM20 localizations reconstructed by TIMEnet, DECODE and ThunderSTORM within the same 1 µm^2^ mitochondrial region. TIMEnet preserves a pronounced short-range correlation component, whereas the corresponding correlations are substantially reduced in DECODE and ThunderSTORM reconstructions. **g**, Schematic illustrating membrane motion guided TOM20 cluster tracking during mitochondrial translation and morphological remodeling. A local displacement field estimated from frame-to-frame contour changes was used to predict each cluster position in the next frame, after which candidate detections were linked by displacement gated Hungarian assignment using positional and area consistency. **h**, TIMEnet reconstruction of TOM20 dynamics, with individual localizations color-coded according to their detection time. Dashed boxes indicate a low-mobility mitochondrial region (**i**) and a highly dynamic region (**ii**) analyzed in **i–r**. **i, j,** TOM20 localizations from representative 15-s intervals in the low-mobility region (**i**, 0–15 s) and highly dynamic region (**j**, 40–55 s), respectively. Cyan curves indicate mitochondrial contours dynamically updated from centroid displacement and morphological deformation at each time point, and magenta circles mark TOM clusters selected for tracking. **k, l,** Mitochondrial contours and TOM-cluster trajectories tracked at 2-s intervals over 0-100 s for the low-mobility (**k**) and highly dynamic (**l**) mitochondria, respectively, with both contours and trajectories color-coded by time. **m, n**, Magnified view of the white boxed regions in **i** and **k**, respectively. **o**, Violin plots of per-track mean TOM20 cluster speeds relative to the mitochondrial outer membrane (pink) and mitochondrial contour-point speeds (blue) in the lower-mobility region at a 10 s lag. The median speeds were 1.15 and 3.29 nm s⁻¹, respectively. **p, q**, Magnified views of the boxed regions in **j** and **l** for the highly dynamic mitochondrion. **r**, Corresponding distributions for the highly dynamic elongating mitochondrion, with median speeds of 1.04 and 5.82 nm s⁻¹, respectively. Scale bars: 500 nm (**a**, **i**, **j**), 1 μm (**h**), 100 nm (**m**, **p**).

Because repeated blinking can generate apparent clustering in PALM data^61, 62^, we first validated TOM20 organization by spatial pair correlation analysis. PC-PALM fitting^62^ over 2.5-120 nm separated repeated-localization and protein-clustering components, yielding a short-range localization uncertainty of σ_s_ = 4.9 nm and a cluster diameter of D_PC_ = 31.4 nm (**Fig. 6e**). Although σ_s_ is not equivalent to the localization precision of an isolated stationary emitter, it provides an empirical proxy for live-cell localization uncertainty, where isolated-PSF estimates are not readily applicable. Other reconstructions showed weaker clustering signatures and broader stochastic components (**Fig. 6f**, **Extended Data Fig. 9**). Using DBSCAN parameters guided by D_PC_ and protein copies, TIMEnet identified numerous discrete clusters with a density of ∼107 clusters µm^-2^ and a mean diameter of 37.3 nm, both closely matching previous reports (**Fig. 6b-d**). Agreement between pair-correlation, DBSCAN analysis and reported TOM cluster dimensions supported the fidelity of TIMEnet-resolved clusters and subsequent membrane-relative tracking.

We next tracked TOM clusters on the moving and deforming mitochondrial membrane. At each time point, mitochondrial motion was estimated from the collective localizations using centroid displacement and contour updating. This membrane motion predicted candidate TOM-cluster positions in the next frame, which were linked by displacement gated Hungarian assignment using positional and area consistency (**Fig. 6g**). The resulting analysis yielded time-dependent mitochondrial morphology and membrane-relative TOM-cluster trajectories over 0-100 s (**Fig. 6h-n, p-q**, **Supplementary Video 4**). We applied this analysis to a low-mobility mitochondrion and a highly dynamic mitochondrion undergoing substantial morphological remodeling with elongation. Over each 10-s interval, the low-mobility mitochondrion and the actively elongating mitochondrion had median contour speeds of 3.29 and 5.82 nm s^-1^, respectively. In the elongating mitochondrion, 3.26% of sampled contour-point measurements (4,376 of 134,088) exceeded 100 nm s^-1^, compared with 0 of 59,477 in the low-mobility mitochondrion. All measurements above this threshold corresponded to outward contour displacement, and in representative frame pairs these measurements mapped to the extending branch. TOM clusters showed similarly low speeds relative to mitochondrial membranes in the two regions, with median per-track mean speeds of 1.15 and 1.04 nm s^-1^, respectively (**Fig. 6o, r**). We further analyzed 10,172 TOM cluster trajectories from 10 mitochondria with diverse motion patterns across three cells and found that the TOM cluster remained similar across mitochondria with near-stationary behavior relative to the outer membrane (1.09 ± 0.11 nm s^-1^ in speed, mean ± s.d.) (**Supplementary Fig. 31**, **Supplementary Table 7**). Previous live-cell single-particle tracking identified a slowly diffusing TOM20 population (D = 0.02 µm^2^ s^-1^)^63^ and showed that linking TOM20 to the TOM complex via TOM7 reduced its mobility^64^. Our measurements are consistent with limited rearrangement of clustered TOM and suggest that collective motion of the mitochondrial membrane may contribute to the apparent displacement of TOM clusters.

## Discussion

A central design principle of TIMEnet is to treat single-molecule emission as a temporally structured process rather than independent PSFs. In simulations with known ground truth, the Markov-chain-informed model achieved higher detection accuracy and lower localization error than the temporal-structure-randomized and mismatched model, with the advantage becoming more pronounced as emitter density increases. This supports the notion that fluorophore photophysical kinetics provide informative temporal constraints for resolving densely overlapping emitters (**Extended Data Fig. 4d**). Notably, strong performance was achieved with conventional CNN and TCN architectures for spatial and temporal feature extraction, suggesting that the underlying principle is largely architecture-independent and may facilitate future implementations with more advanced spatial-temporal models.

A second feature of TIMEnet is its multi-candidate output representation, which relaxes the one-emitter-per-pixel output constraint of conventional grid-based localization networks. Existing artifact-control strategies often improve fidelity by rejecting biased or low-confidence localizations^34, 40, 41^. This does not increase the underlying localization accuracy and therefore substantially reduces sampling density under crowded conditions, compromising practically achievable resolution. TIMEnet instead allows additional emitters to be represented independently, improving accuracy while preserving the dense sampling needed for structural reconstruction. This capacity is nevertheless limited by the finite information available within a single camera pixel: as candidate number increases, the information available to distinguish individual emitters decreases, while candidate-to-emitter assignment becomes increasingly ambiguous. In our experiment, increasing *K* from *1* to *2* substantially extended the accessible density range, whereas *K=3* markedly increased training cost and complexity with limited further improvement (**Extended Data Fig. 3**, **Supplementary Figs 11**, **12**). Future work may therefore benefit from more efficient adaptive candidate representations rather than simply increasing the number of candidates.

The advantage of matched temporal kinetics highlights a more fundamental challenge for simulation-trained localization: live-cell SMLM samples a highly heterogeneous ensemble of photophysical and imaging states that cannot be captured by a single estimated parameter set. In our work, a single generalized model for the imaging system robustly processed fluorophores with distinct switching mechanisms and emission brightness, across fixed- and live-cell conditions, diverse backgrounds and SNRs, and emitter densities spanning ∼0.3-6.9 µm^-2^. In live cell imaging, generalized training may therefore offer a more robust solution than dataset-specific parameter matching by directly incorporating experimental variability into the localization problem.

Extending TIMEnet to 3D localization is an important next step. 3D SMLM relies on PSF engineering approaches (e.g., biplane, astigmatic, double helix PSF models) which increase the footprint of emission patterns and thus overlap. However, these effects primarily alter spatial information without changing the temporal emission structure central to TIMEnet. We therefore expect its temporal inference and multi-candidate design to provide a strong basis for volumetric SMLM imaging of nanoscale dynamics in living specimens.

## Data availability

The generalized training dataset used for simulation model and cell model in this study, patterned simulation datasets for benchmark in **Fig.2**, fixed-cell SMLM data in **Figs 3** and **4**, live-cell PALM data in **Figs 5** and **6** supporting this study have been deposited in **Zenodo**. The datasets will be made publicly accessible upon publication. Other training datasets and SMLM imaging datasets are available upon request due to the excessive file size.

## Code availability

The Python codes of TIMEnet, MATLAB codes for training data generation, SMLM localization data reconstruction and analysis, several representatives pretrained models and some example data for testing are available in **Zenodo** through the private link above and will be publicly accessible on GitHub (https://github.com/HuanglabPurdue/TIMEnet) upon publication.

## Acknowledgements

We thank Dr. W.-H. Wang, Dr. H. Zhao, and Bindley Bioscience Center, Purdue University, Purdue Imaging Facility for help in stable cell line generation, Janelia Research Campus and Dr. L. Lavis for providing fluorescent dyes used in this study, Dr. C. Obara for helpful comments on the manuscript. This work was supported by the grants from National Institutes of Health (NIH) (R35GM119785 to **F.H.** and R35GM119787 to **Q.D.**).

## Author contributions

**Y.Z.**, **H.L.**, **L.F.**, and **F.H** conceived the project. **Y.Z.** and **H.L.** characterized and modeled single-molecule photophysics. **H.L.** and **L.F** developed TIMEnet. **H.L.** performed simulation-based validation and benchmarking. **Y.Z.** acquired SMLM data. **Y.Z.** and **C.B.** performed cell-based experiments and biological data analysis. **Y.Z.**, **L.F.** and **H.-C.G.** built the TIRF imaging system. **Y.F.** developed the TOM20 cluster-tracking and analysis method. **D.H.K.**, **C.Z.** and **Q.D.** provided the MEF–paxillin samples and paxillin-expression characterization. **F.H.** supervised the study. **Y.Z.** and **H.L.** prepared the figures, videos, and organized the data. All authors wrote the manuscript.

## Methods

### Loss function for TIMEnet

TIMEnet was trained using a composite loss for emitter detection, subpixel localization and intensity estimation. For each input image sequence, the network outputs *K* candidate predictions at every pixel. Each candidate comprises an emitter probability *p_k_*_,*n*_, a subpixel offset **l***_k_*_,*n*_ = (*x_k_*_,*n*_, *y_k_*_,*n*_) relative to the pixel center, bounded to ±0.5 pixel by a scaled tanh activation, and a normalized intensity *I_k_*_,*n*_. Here, *n* ∈ {1,…, *N*_pix_} indexes pixels and *k* ∈ {1,…, *K*} indexes candidate slots, so that the network can represent up to *K* emitters within each pixel.

#### Matching strategy

Before the loss was calculated, predicted candidates were matched to ground-truth emitters independently within each pixel. Let

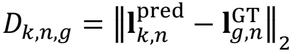

denote the Euclidean distance between the predicted position of candidate *k* and the position of ground-truth emitter *g* at pixel *n*. To improve training stability, we used a hybrid matching strategy in which the first candidate slot served as the primary emitter predictor. Candidate *k* = 1 was first assigned to its nearest ground-truth emitter, which was then removed from the matching pool. For pixels containing multiple emitters, the remaining candidates were assigned to the remaining ground-truth emitters using the Hungarian algorithm, minimizing their total localization distance. Let ℳ*_n_* denote the set of candidate indices matched at pixel *n*, and let *π_n_*(*k*) denote the ground-truth emitter assigned to candidate *k*. The presence label *o_k_*_,*n*_ was set to 1 if *k* ∈ ℳ*_n_* and to 0 otherwise. The probability loss was evaluated over all candidate slots, whereas the localization and intensity losses were evaluated only over matched candidate–emitter pairs.

#### Composite loss

The total training loss was defined as

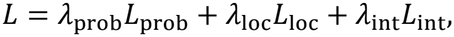

where *λ*_prob_ = 1, *λ*_loc_ = 1 and *λ*_int_ = 0.1.

The probability loss *L*_prob_ was formulated as the binary cross-entropy between *o_k_*_,*n*_ and *p_k_*_,*n*_, averaged over all *K* × *N*_pix_ slots:

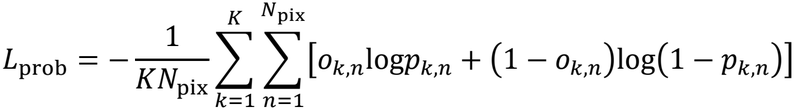

The localization loss *L*_loc_ penalized the squared error between predicted and ground-truth subpixel positions over all matched pairs:

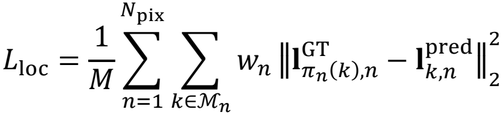

Because the imaging process yields a single total photon count at each pixel rather than emitter-resolved signals, the intensity loss used the normalized total intensity at pixel 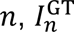, as a shared regression target for all matched candidates at that pixel. To obtain normalized intensities, the photon count of each emitter was summed over all frames of the sequence and divided by the maximum of these sums among all emitters in the same image sequence. The intensity loss was defined as the mean squared error

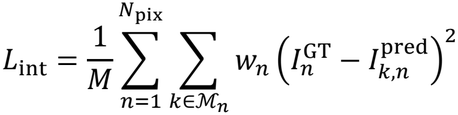

In both *L*_loc_ and *L*_int_, *M* = ∑*_n_* | ℳ*_n_*| is the total number of matched pairs in the batch. If a pixel contained no ground-truth emitters, ℳ*_n_* = ⌀ and only *L*_prob_ contributed at that pixel. To account for pixels containing multiple emitters, each matched pair at pixel *n* was weighted by

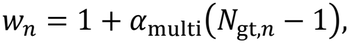

where *N*_gt,*n*_ is the number of ground-truth emitters at pixel *n* and *α*_multi_ is a hyperparameter (set to 1 in this study).

### Training data generation

TIMEnet was trained on image sequences simulated with a realistic model of the image formation process, incorporating dye blinking kinetics (**Supplementary Notes 1-3**), a realistic point spread function (PSF) and camera shot noise. To generalize across datasets acquired under the same imaging conditions, the training data covered a wide range of photon counts per emitter, uniform and structured background levels, and emitter densities (**Supplementary Tables 2 and 3**). Emitter positions were drawn from a uniform distribution in 3D space, with axial positions sampled within ± 0.1 µm of the focal plane. Although the present model performs 2D localization, including axial variation during training ensured robustness to small axial displacements of emitters.

#### Point spread function

The PSF describes the image formed by a single point emitter and is a fundamental characteristic of a microscope. We approximated the PSF as spatially invariant across the field of view. Given an object *O*(**r**) in the object plane, the resulting image *I*(**r**) is

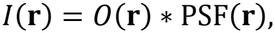

where ∗ denotes convolution. We modeled the PSF using a scalar pupil function expressed in Zernike polynomials:

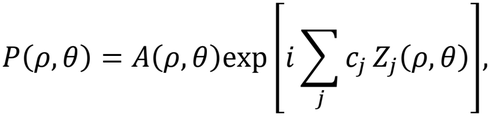

where (*ρ*, *θ*) are polar coordinates in the pupil plane, *A*(*ρ*, *θ*) is the pupil amplitude, *Z_j_*(*ρ*, *θ*) is the *j*-th Zernike polynomial (Wyant ordering) and *c_j_* is its coefficient in radians. The PSF was obtained as

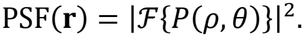

This formulation provides a physically interpretable and flexible representation of the PSF and allows optical aberrations to be incorporated by adjusting the coefficients *c_j_*. The nominal PSF was aberration-free. To improve robustness against the small optical aberrations present in real microscopes, the coefficients of Zernike modes 5-9 were drawn independently from N(0,0.03) for each emitter, where N(*μ*, *σ*) denotes a normal distribution with mean *μ* and standard deviation *σ*. To account for additional blurring in the experimental system, the simulated PSFs were further convolved with a normalized 2D Gaussian kernel (OTF rescale). The kernel width *σ*_OTF_ was specified in frequency space (µm⁻¹), corresponding to a real-space standard deviation of 1/(2*πσ*_OTF_). The numerical aperture, emission wavelength, refractive index, pixel size and *σ*_OTF_ used for each model are listed in **Supplementary Tables 2 and 3**.

#### Camera model

All experimental datasets in this work were recorded with an sCMOS camera and converted to photon counts using the camera offset and gain before analysis (see Data preprocessing). Accordingly, simulated images were expressed directly in photons, and we modeled the dominant noise source, shot noise arising from the stochastic nature of photon detection. The observed photon count *s_i_* in pixel *i* follows a Poisson distribution,

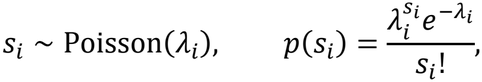

where *λ_i_* is the expected number of photons in pixel *i*.

#### Image sequence generation

For each simulated emitter, we generated a time-dependent intensity trace that captured stochastic photoblinking. Photoblinking can be modeled as a discrete-time Markov process in which the emitter transitions between ON, OFF and photobleached states according to a transition matrix T. When the kinetics of a specific fluorophore were available, T was supplied directly (**Supplementary Notes 1–3**). In the general case, we adopted a simplified implementation in which each trace consisted of a single ON interval with random onset and duration. This simplification was designed to cover the space of possible blinking patterns uniformly rather than to reproduce the statistics of any single transition matrix, exposing the network to a broad and unbiased range of blinking behaviors. The resulting binary trace *b_e_*(*f*) ∈ {0,1} indicates whether emitter *e* is ON in frame *f*.

Each emitter was assigned a peak intensity *A_e_*, sampled uniformly for each emitter and image sequence within the range given in **Supplementary Tables 2 and 3**, with frame-to-frame Gaussian fluctuations of standard deviation 0.1*A_e_* to emulate intensity variability during emission. The intensity of emitter *e* in frame *f* was therefore

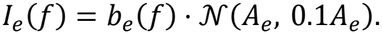

To generate frame *f*, the normalized PSF of each emitter, PSF*_e_*(**r**), computed from its 3D position as described above, was weighted by *I_e_*(*f*) and summed over all *N_e_* emitters. A spatially uniform background *β*(*f*), sampled for each image sequence, and a structured background generated from multi-octave Perlin noise *η*(**r**) and scaled by an amplitude *γ* were added to emulate out-of-focus fluorescence and non-uniform illumination. The ranges of *β* and *γ* are listed as background intensity and heterogeneous background intensity, respectively, in **Supplementary Tables 2 and 3**. The expected photon image for frame *f* was therefore

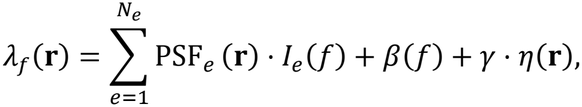

and the observed image was generated by applying the camera model above to each pixel.

### Training details

The network was optimized using the Adam optimizer with an initial learning rate of 2×10⁻³ and a batch size of 128, followed by cosine annealing to a minimum learning rate of 1×10⁻⁷. Each simulated dataset was randomly split into training and validation subsets at a ratio of 9:1. Training ran for 10 epochs on two NVIDIA GeForce RTX 3080 GPUs and took approximately 20 h. A separate model was trained for each imaging system and simulation setting (**Supplementary Tables 2 and 3**), and each trained model can be applied directly to datasets acquired under the corresponding imaging conditions.

### Data preprocessing and post-processing for TIMEnet inference

Raw image sequences were first corrected for camera offset and gain. Candidate regions containing potential single-molecule signals were identified using difference-of-Gaussians (DoG) filtering, followed by temporal maximum projection and local-maximum detection. The image sequences were then divided into overlapping 16 × 16-pixel patches, and only patches containing candidate signals were selected for inference. Each patch was independently normalized using min–max normalization across its spatial and temporal dimensions, consistent with the normalization applied to the simulated training data.

For each pixel, TIMEnet generated multiple emitter candidates, each characterized by a detection probability, a subpixel offset and a normalized intensity. Predicted localizations were filtered using predefined probability and intensity thresholds. The resulting subpixel coordinates were transformed into the original image coordinate system, and localizations with invalid or out-of-bounds coordinates were excluded.

For image sequences containing strong, spatially localized background signals, such as autofluorescence or fluorescent contaminants, an optional background subtraction was applied. A pixel-wise background map was estimated from a user-defined percentile of the temporal intensity distribution and subtracted from the image sequence before candidate detection to suppress persistent background contributions.

### Benchmarking against existing methods

DECODE and HAWK were run with their default procedures, except that for DECODE the emitter density of the training simulations was set to the value estimated from each dataset and the axial range was fixed at ±200 nm for 2D localization. ThunderSTORM parameters are listed in **Supplementary Table 6**.

### Evaluation metrics

Performance on simulated datasets was evaluated using two metrics. First, detection accuracy was quantified using the Jaccard index (JI), which measures how well an algorithm detects all emitters while avoiding false positives:

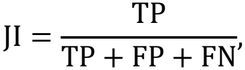

where TP, FP and FN denote true positives, false positives and false negatives, respectively. Predicted localizations were matched to ground-truth coordinates within a radius of 250 nm.

Second, localization accuracy was quantified by the mean Euclidean localization error (in nm) over matched pairs:

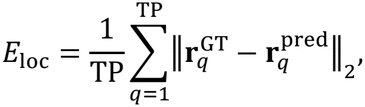

where 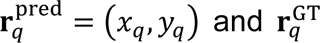 are the predicted and ground-truth coordinates of the *q*-th matched pair.

For all simulated datasets, we swept the confidence threshold of each algorithm (detection probability for TIMEnet, prediction uncertainty for DECODE and xy-sigma for ThunderSTORM) and report the JI and localization error at the threshold that maximized the JI.

### Generation of predefined test patterns

To evaluate spatial resolution, we designed a synthetic test pattern composed of several types of structures (**Supplementary Fig. 5**). All coordinates were generated in physical units, with an effective field of view corresponding to the central 12 × 12 pixels (pixel size, 130 nm), spanning 1.56 × 1.56 µm².

The pattern comprised three types of structures. The first was a set of parallel lines oriented along both the x and y directions, with seven lines in each orientation. The center-to-center spacing between adjacent lines decreased progressively (0.20, 0.10, 0.05, 0.05, 0.02 and 0.02 µm), providing a range of spatial frequencies for resolution assessment. Each line consisted of 10,000 localizations uniformly distributed along its length, with a lateral perturbation of approximately 10 nm to emulate localization noise. The second type consisted of hollow rings on the left side of the pattern: three rings with radii of 0.10, 0.05 and 0.025 µm towards the center, and three rings with radii of 0.05, 0.025 and 0.01 µm in the lower-left region, each generated by uniform angular sampling along its circumference. The third type consisted of three solid discs on the right side of the pattern with radii of 0.10, 0.05 and 0.025 µm, generated by area-uniform polar sampling, in which the radial coordinate was scaled by the square root of a uniform random variable to ensure uniform point density across the disc.

All coordinates were merged and converted to pixel units by dividing by the pixel size, yielding the ground-truth pattern used for subsequent simulation and reconstruction. For each image sequence, emitter positions were randomly drawn from these ground-truth coordinates.

### Simulation of moving emitters

To evaluate whether TIMEnet can accurately localize moving emitters, we generated test datasets in which emitter motion was simulated using a 2D fractional Brownian motion (fBM) model^65^. For each trajectory, the Hurst exponent was sampled independently as *H* ∼ *U*(0,0.999) to cover a broad range of motion behaviors. To evaluate TIMEnet under different levels of molecular mobility, four datasets were generated with the diffusion parameter *C* sampled from *U*(10^−5^, 2 × 10^−4^), *U*(0.01, 0.03), *U*(0.1, 0.3), and *U*(0.5, 1.2) pixel^2^/frame, respectively ( *U*(8.5 × 10^−6^, 1.7 × 10^−4^), *U*(8.5 × 10^−3^, 0.025), *U*(0.085, 0.254), and *U*(0.423, 1.01) *μ*m^2^ s^−1^, respectively). All other simulation parameters were identical across the four datasets. The resulting fBM trajectories were used to generate image sequences for TIMEnet evaluation.

### Simulation of multiple emitters within a single pixel

To evaluate the ability of TIMEnet to resolve multiple emitters within a single pixel, we generated image sequences in which the number of initial emitters was sampled from N(5,2) and rounded to the nearest integer. For each initial emitter, two additional emitters were placed randomly within the same pixel, resulting in three emitters per occupied pixel. All other steps followed the standard data generation pipeline described above. To evaluate the effect of the number of output candidates *K*, we constructed three sets of ground-truth labels: for *K* = 1, only the first emitter in each pixel was retained; for *K* = 2, the first two emitters were retained; and for *K* = 3, all three emitters were retained. This design enabled a controlled comparison of localization performance across output capacities under identical imaging conditions.

### DECODE and TIMEnet on Simulated Uniformly Distributed Emitters

A simulated dataset with uniformly distributed emitters was generated by randomly sampling emitter positions across the field of view (FOV). The same dataset was independently processed using DECODE and TIMEnet to evaluate potential spatial bias in the predicted localizations.

We first visualized the localization density across the entire FOV. Each camera pixel was divided into 40 × 40 sub-pixel bins, and the localization density was calculated for each bin.

To further quantify systematic sub-pixel localization bias, all predicted localizations across the FOV were folded into a single canonical camera pixel according to their fractional coordinates:

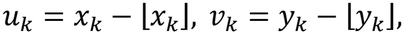

where *x_k_* and *y_k_* are the predicted coordinates of the *k*-th localization, and *u_k_*, *v_k_* ∈ [0, 1)represent its relative position within a camera pixel.

The folded pixel was divided into *M* × *M*sub-pixel bins (*M* = 40 in this study). Let *N_i_*denote the number of localizations in the *i*-th sub-pixel bin and *N̅* the mean localization count across all *M*^2^bins:

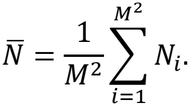

The relative localization-density deviation of each bin was calculated as

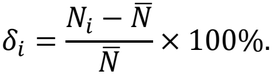

For an unbiased localization model applied to uniformly distributed emitters, the folded localization distribution is expected to be spatially uniform, resulting in *δ_i_* values close to zero. A larger absolute *δ_i_* therefore indicates stronger systematic sub-pixel localization bias.

### Analysis of periodic localization artifacts

Localizations within a 1.8 × 1.8 µm region were projected onto the X axis using 5-nm bins. A slow varying trend was estimated using a 100-nm moving average. The trend was subtracted from the projection, and the residual was divided by the local trend and mean-centered. Periodicity was evaluated using the fast Fourier transform (FFT) and autocorrelation of the normalized residual. Autocorrelation was normalized to unity at zero lag and displayed for positive lags up to 500 nm. The full autocorrelation sequence, including positive and negative lags, was also mean-centered and subjected to FFT. FFT magnitudes were plotted at positive, nonzero spatial frequencies without additional amplitude normalization.

### Coverslip cleaning

25-mm-diameter #1.5 coverslips (Thorlabs CG15XH) were soaked in 1 M KOH aq (Fisher P250-1) and ultrasonicated for 15 min using an ultrasonic cleaner (Branson M2800H). Subsequently, the coverslips were washed thoroughly by sonicating for 15 min in HPLC water (Fisher W5-4), 200-proof ethanol (Fisher BP28184), and HPLC water one after another. After drying in an oven (Avantor 89508-424) at 110 °C for 1 hr, the coverslips were further sterile under UV for 2 hr for cell seeding or directly applied for *in vitro* sample preparation without sterilization.

### Preparation of Alexa Fluor 647 dye on coverslip

Precleaned coverslips were immersed in a freshly prepared 5 vol% solution of 3-Triethoxysilylpropylamine (APTES, Sigma-Aldrich 440140) in anhydrous toluene for 10 min. The coverslips were then rinsed twice with anhydrous toluene and washed three times with acetone following dried in an oven at 110 °C for 1 h. After cooling down the coverslip to room temperature, 300 μL of 1 nM of Alexa Fluor™ 647 NHS Ester (Invitrogen A37573) in 100 mM carbonate buffer (Thermo Scientific Chemicals J62610-AP) were added on to the coverslip surface and incubated for 2 hrs. The coverslip was washed with PBS twice, then 80 μL of freshly prepared *d*STORM imaging buffer (described later in *d*STORM sample mounting section) was applied, another coverslip was placed on top, and the sample was sealed with two-component silicone dental glue for subsequent imaging procedures.

### Preparation of PA-JF_549_ dye on coverslip

500 μL poly-L-lysine (Sigma-Aldrich P4832-50ML) was dropped onto a precleaned coverslip and incubated at room temperature. After 30 minutes of incubation, the poly-L-lysine was removed and 300 μL of 2 ng/mL PA Janelia Fluor® 549, NHS ester (TOCRIS 6149/300U, diluted in 100 mM NaHCO_3_ with PBS from 2 mg/mL of DMSO stock solution) was added on to the coverslip surface. After incubating at room temperature for 1 hr, the coverslip was washed with PBS twice and mounted into the Attofluor™ Cell Chamber (Invitrogen A7816), and 2 mL 100 mM Tris (VWR JT4109-02) was added for PALM imaging data acquisition at 37°C.

### Cell culture

COS-7 (ATCC CRL-1651) and MEFs (ATCC CRL-2991) cells were cultured in Dulbecco’s modified Eagle’s media (DMEM, high glucose, GlutaMAX™ Supplement, Gibco 10566) with 10% v/v fetal bovine serum (FBS, Gibco A5670701) and 100 U/mL penicillin-streptomycin (P-S, Gibco 15070063) in a 5% CO_2_ humidity incubator at 37 °C.

U2OS-CRISPR-NUP96-SNAP Cells (Cytion 300444) were grown in McCoy’s 5A (Gibco 16600) supplemented with 10% v/v FBS and 100 U/mL P-S. The culture conditions were maintained at 37 °C with 5% CO₂ in a humidified incubator.

### Fixation and immunofluorescence labeling of Rtn4b

Cells were seeded on cleaned coverslips at ∼60% confluency and grown overnight. After briefly washed with prewarmed PBS, 1 mL of prewarmed PBS containing 3% v/v paraformaldehyde (PFA, Electron Microscopy Sciences 15710) and 0.5% v/v glutaraldehyde (GA, Electron Microscopy Sciences 16020) was slowly added, and the cells were incubated at room temperature for 15 min. The GA-treated samples were additionally treated with freshly prepared 1 mg/mL sodium borohydride (NaBH_4_, Sigma-Alderich 452882) in PBS for 7 min to reduce background fluorescence. The coverslips were then washed three times with PBS and gently rocked in block buffer containing 0.4% v/v Triton X-100 and 5 % of Normal donkey serum (Jackson ImmunoResearch 017-000-001) in PBS for 30 min at ambient temperature. Primary antibody labeling was performed at 4 °C overnight with sheep polyclonal anti-Rtn4b (R&D Systems AF6034) diluted 1:200 in blocking buffer. After trice washes with blocking buffer, the coverslips were incubated with Alexa Fluor 647–conjugated secondary antibody (donkey anti-sheep IgG, Invitrogen A-21448, diluted 1:1000 in blocking buffer) for 45 min at room temperature. After incubation, cells were washed 3 times with 0.05% v/v Triton X-100 and stored in PBS.

### Fixation and labeling of actin filaments with phalloidin conjugates

Cells were seeded on cleaned coverslips at ∼60% confluency and incubated overnight at 37 °C with 5% CO_2_. Before fixation, the cells were washed once with prewarmed PBS. Then, the cells were fixed with 37 °C pre-warmed 4% v/v paraformaldehyde (PFA, Electron Microscopy Sciences 15710) in PBS with gentle rocking at room temperature for 15 min. After fixation, cells were rinsed twice with PBS and blocked with 1% Bovine Serum Albumin (BSA, Jackson ImmunoResearch 001-000-162) and 0.2% Triton X-100 (Sigma-Aldrich X100) in PBS with gentle rocking at room temperature for 30 min. After blocking, the cells were incubated with Alexa Fluor™ 647 Phalloidin (Invitrogen A22287) diluted 1:400 in the block buffer overnight at 4 °C. Cells were then rinsed three times with PBS and stored in PBS at 4 °C. To minimize the dissociation of phalloidin from actin filaments, it is recommended that samples be used immediately for STORM imaging.

### Fixation and two-color labeling of Nup96 and GlcNAc

U2OS-CRISPR-NUP96-SNAP Cells were seeded on precleaned 25-mm-diameter #1.5 coverslips and cultured until the confluence of the cells reached 70%. Cells on the glass coverslips were prefixed in prewarmed PFA (2.4% w/v in PBS) for 30 seconds, followed by permeabilization for 5 min in prewarmed 0.4% v/v Triton X-100. Fixation was then completed in PFA (2.4% w/v in PBS) for another 30 mins. The PFA was quenched for 5 min in NH_4_Cl (100 mM in PBS) and was then washed 3 times in PBS. The fixed cells were blocked with 4 drops of Image-iT™ FX (Thermo Fisher Scientific I36933) for 5 minutes and then incubated in the staining solution containing 1 μM of BG-Alexa Fluor® 647 (New England BioLabs S9136S) and 0.4% v/v Triton X-100 in PBS for 1.5 hrs. Cells were washed three times with 0.4% v/v Triton X-100 (5 min incubation for each wash) and subsequently blocked by 5% v/v normal goat serum (NGS, Invitrogen 10000C) in 0.4% v/v Triton X-100 for 1 hr. After blocking, the sample was incubated with 1:250 diluted Wheat Germ Agglutinin (WGA) Conjugates-CF568 (Biotium 29077-1) 5% v/v NGS for 20 min, rinsed 3 times with 0.4% v/v Triton X-100, post-fixed by 4% v/v PFA for 10 min, and stored in PBS at 4°C.

### *d*STORM sample mounting

For fixed cell imaging, the coverslip with specimen was mounted into an Attofluor™ Cell Chamber (Invitrogen A7816). 1000 µL of *d*STORM imaging buffer with 50 mM Tris (VWR JT4109-02), 50 mM sodium chloride (NaCl, Fisher Scientific S271-500), 100 mg/mL D-glucose (Fisher Scientific D16-500), 143 mM 2-mercaptoethanol (Sigma-Aldrich M3148), 270 U/mL Glucose oxidase (Sigma-Aldrich G7141-50kU), and 4 kU/mL Catalase (Sigma-Aldrich C40-100MG) was added to the chamber. Then, 2 mL of high purity mineral oil (Thermo Scientific Chemicals J62592.AE) was carefully added on top of the imaging buffer liquid surface to seal the buffered sample system.

### High-density *d*STORM data acquisition

All *d*STORM data were recorded on a custom-built total internal reflection fluorescence (TIRF) setup (**Supplementary Fig 1**) equipped with a 523 nm (CNI MLL-FN-523.5/300 mW-EB20973), a 560 nm (MPB Communications 2RU-VFL-P-500-560, 2000 mW) and a 647 nm (MPB Communications 2RU-VFL-P-2000-647-B1R, 2000 mW) laser for excitation, a 405 nm (CrystaLaser DL-405-100/100 mW) laser for activation, a sCMOS camera (ORCA-Fusion Digital CMOS, Hamamatsu C14440-20UP) with an effective pixel size of 108 nm, and an Olympus UPlanApo 60x/1.50 Oil HR high NA objective. Laser power was controlled by an acousto-optic tunable module (AA Optoelectronic AOTFnC-400.650-TN), and the laser light was guided through a polarization-maintaining single-mode fiber (Thorlabs PM-S405-XP). An adjustable mirror was used to switch between wide field (epi), highly inclined and laminated optical sheet (HILO), and total internal reflection fluorescence (TIRF) illumination modes. Emission light was separated from the excitation and activation light with a proper combination of a dichroic mirror and a suppression filter installed in an Olympus U-MF2 filter cube for each excitation laser. We used a Chroma T588lpxr dichroic and a Semrock FF01-600/52-25 bandpass filter for all the live cell PALM data. Objective and filter cubes were installed into an inverted microscope stand (Olympus IX73). Initially, the sample was excited with a 647 or 560 nm laser at low intensity, ∼ 55 W/cm^2^, to locate a region of interest. Subsequent blinking data collection occurred at a higher laser intensity of 2-6 kW/cm^2^ with a frame rate of 50 Hz. We gathered high-density blinking data across approximately 10 cycles, each consisting of 2,000 frames. For actin imaging, 80 cycles were acquired (160,000 frames in total) to provide a low-density reference for comparison with conventional single-emitter localization algorithms.

### Resolution metrics measurement

Image spatial resolution was quantified using full width at half maximum (FWHM), Fourier ring correlation (FRC) and decorrelation analysis. For FWHM measurements, cross-sectional intensity profiles were binned at 10-nm intervals and fitted with Gaussian functions, from which FWHM values were extracted. FRC^66, 67^ and image decorrelation analysis^68^ were analyzed following established methods. To assess spatial variations in resolution across the field of view, localized emitters were divided into a 5 × 5 grid based on their spatial positions, and local resolution was computed independently for each grid cell. For decorrelation analysis, we estimated the optimal reconstruction pixel size for each method and each grid cell, which reflects the best achievable resolution in different regions of the field of view and for different reconstruction methods. All analyses were implemented in MATLAB, and the corresponding code is available in our GitHub repository.

### NPC orientation analysis

Two elliptical ROIs were manually drawn around the projected Nup96 rings to estimate their centers, major-axis orientation and ellipticity. NPC tilt was calculated from the mean minor-to-major axis ratio 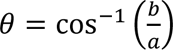, and the projected rings were reconstructed using a fixed diameter of 107 nm. The constrained two-ring model was then overlaid on the SMLM reconstruction to visualize NPC orientation.

### Nup96 cluster size analysis

Nup96 cluster widths were quantified from drift-corrected localization coordinates using custom MATLAB code (GitHub available). Cluster centers were manually selected in time-ordered reconstructions, and the same centers were used for time-shuffled reconstructions. Regions in a 20-nm selection radius containing at least 20 localizations were fitted with an isotropic two-dimensional Gaussian using maximum-likelihood estimation that accounted for truncation by the circular selection region. Cluster width was reported as the FWHM, calculated as 2.355 times the fitted Gaussian standard deviation.

### Stable cell line generation using Lentivirus

The lentiviral particles were designed and constructed by VectorBuilder Inc. and contain the following vectors: a HaloTag expression vector targeting human Rtn4b (VB230512-1421eyq), a SNAP-tag expression vector targeting human TOMM20 (VB240227-1423sse). COS-7 cells were seeded in 24-well plates at a density of 1.2 × 10^5^ cells per well. After overnight incubation, cells were infected with lentiviral particles expressing an Rtn4-HaloTag or hTOMM20-SNAP according to the manufacturer’s protocol (MOI = 1.5) using polybrene transfection reagent and subsequently kept in a 5% CO_2_ incubator at 37 °C for 48 h. The medium was replaced with a fresh, complete culture medium, and the cells were cultured for 2 days after transduction. Cells were subjected to blasticidin (Gibco A1113903) or puromycin (Gibco A1113802) selection for an additional 72 h. The picked single colonies of the transfected cells were further sub-cultured in a 96-well plate and selected by the guidance of fluorescence microscopy for the homogeneity of expression level.

For MEF cells, lentiviral constructs were co-transfected with pCMV-dR8.2 dvpr and pCMV-VSV-G into HEK293T cells using Lipofectamine 3000 (Invitrogen, L3000001). Viral supernatants were collected at 48 and 72 h post-transfection and concentrated using Lenti-X Concentrator (Takara Bio, 631232). MEF cells (1×10^6^) were infected with concentrated virus in complete medium containing 4 µg ml⁻¹ polybrene by spin infection (2,500 × g, 1.5 h), cultured for 3 d, and selected with 1 µg ml⁻¹ puromycin to generate stable cell lines.

### Generation of the paxillin knockdown–rescue construct

A pLKO-based lentiviral vector containing a mouse paxillin shRNA and CMV-driven, HaloTag-fused, shRNA-resistant mouse paxillin was generated through In-Fusion cloning. The mouse paxillin shRNA hairpin loop sequence of GAACTACATTTCAGCCCTCAACTCGAGTTGAGGGCTGAAATGTAGTTC was used. The mouse paxillin coding sequence was generated from pmCherry–Paxillin (Addgene plasmid #80029) and then introduced silent mutations to be shRNA resistant. The following primers are used to make the mouse paxillin shRNA resistant:

Forward: ATTATATCTCTGCGCTGAACACCCTCTGGCACCCC

Reverse: GCGCAGAGATATAATTCTCCAGGATGGCACGGGC

### Western blotting

Wild-type MEF cells and MEF cells expressing pLKO–mouse paxillin shRNA–CMV–HaloTag–shRNA-resistant mouse paxillin were collected at 1×10^5^ cells per condition and lysed in RIPA buffer (Thermo Fisher Scientific, 89900) supplemented with PMSF protease inhibitor cocktail (Thermo Fisher Scientific, 36978). Proteins were separated by SDS–PAGE and transferred to PVDF membranes (Thermo Fisher Scientific, 88518) using a Mini-PROTEAN Tetra electrophoresis system (Bio-Rad). Membranes were blocked for 30 min in PBS containing 0.1% Tween-20 and 5% milk, then incubated overnight at 4 °C with anti-paxillin antibody (rabbit IgG; Invitrogen, PA5-34910; 1:1,000) and anti-α-tubulin monoclonal antibody (mouse IgG1; Invitrogen, A11126; 1:1,000). After washing, membranes were incubated for 1 h at room temperature with goat anti-rabbit IgG (Invitrogen, SA535571) and goat anti-mouse IgG (Invitrogen, 35518) secondary antibodies diluted 1:5,000 in PBST. Fluorescence was imaged and quantified using a LI-COR Odyssey imaging system. Expression analysis results see **Supplementary Fig 30**.

### Transient mammalian cell transfection

COS-7 cells were overnight cultured on precleaned 25-mm-diameter #1.5 coverslips in phenol red-free DMEM (FluoroBrite™ DMEM, Gibco A1896701) containing 10% FBS (imaging media) at 40% confluency. Plasmid (Halo-Sec61-C-18, Addgene plasmid 123285) transfection was performed using Lipofectamine 3000 (Invitrogen L3000-008) according to the manufacturer’s specifications, using ∼2,600 ng per well in 6-well plates (Corning, CLS3516) and incubating for 36 hrs in the incubator at 37 °C before PALM labeling.

Selected COS-7-Rtn4-Halo cells were overnight cultured on precleaned 25-mm-diameter #1.5 coverslips in imaging media at 40% confluency. Plasmid (mEos3.2-Calnexin-N-14, Addgene plasmid 57445) transfection was performed using Lipofectamine 3000 following the same protocol as Sec61β described above.

### Live cell PALM labeling

Cells were overnight cultured on precleaned 25-mm-diameter #1.5 coverslips in imaging media at ∼60% confluency and then labeled by incubating with 300 nM PA-JF_549_-HaloTag ligand or 5 µM PA-JF_549_-SNAP-tag ligand (a generous gift from Dr. Luke D. Lavis, Janelia Research Campus, HHMI, Ashburn, VA) in imaging media for 1 hr (PA-JF_549_-HaloTag ligand, ER sample) or 3 hrs (PA-JF_549_-SNAP-tag ligand) at 37°C preventing from light. Regarding the Paxillin sample, cells were only incubated with 300 nM PA-JF_549_-HaloTag ligand for 15 min at 37°C to reduce the background induced by the entrance of the dye molecules into the cytoplasm. After washing twice with PBS, the coverslips were mounted into the Attofluor™ Cell Chamber, and 2 mL imaging media (prewarmed at 37°C) was added for PALM imaging. Cells were stabilized for 20 min at 37°C 5% CO_2_ incubator before imaging.

### Live cell PALM data acquisition

Live cell PALM data were taken by the custom-built total internal reflection fluorescence (TIRF) setup described above. During imaging data acquisition, cells were maintained alive at 37 °C and 5% CO_2_ using a stage-top incubator (Tokai-hit STXG-WSKMX-SET). Images were acquired with 20 ms exposure time and actual 560-nm excitation laser powers in the back focal plane using peak power densities of ∼1.2-2.0 kW cm^-2^. The PA-JF_549_ / mEos 3.2 labels were photoconverted by a 405 nm laser activation at 0.3-5 W cm^-2^. The setup components were controlled using custom LabView (2015 32bit) software.

### ER membrane lines separation analysis

Regions containing two resolved ER membrane lines were manually selected from TIMEnet reconstructions. Localization coordinates within each region were transformed by principal-component analysis (PCA), with the first principal component defining the longitudinal direction of the tubule and the second defining the transverse direction. Localizations were then separated into two membrane lines by one-dimensional *k-means* clustering (*k* = 2) along the second principal component. Each line was independently fitted with a smoothing spline over their shared longitudinal range. The mean perpendicular distance between the fitted splines was calculated in PCA space, converted to nanometers using the reconstruction pixel size, and used as a measure of ER tubule width. A schematic workflow and representative examples are provided in **Supplementary Figs. 28 and 29**, and the corresponding MATLAB code is available in the GitHub repository.

### Spatial pair-correlation and PC-PALM analysis

Spatial pair-correlation functions *g*(r) were calculated from pairwise localization distances using 5-nm radial bins and normalized against 500 Monte Carlo simulations of randomly distributed localizations within the same ROI to account for finite-region geometry. The resulting correlation curves were fitted using a PC-PALM^62^ model that separates repeated-localization and protein-clustering contributions:

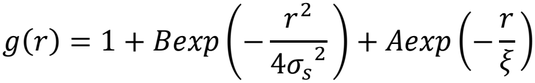

where the stochastic repeated-localization component is

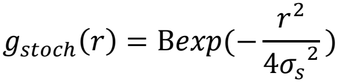

and the protein-clustering component is

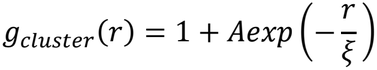

Here, σ_s_ describes the width of the stochastic repeated-localization component, whereas ξ is the protein correlation length; the corresponding cluster diameter was defined as D_PC_ = 2ξ. Fits were performed over 2.5–120 nm. The corresponding MATLAB code is available in the accompanying GitHub repository.

### TOM20 cluster analysis

TOM20 clusters were identified by DBSCAN^69^ with a neighborhood radius of ε = 15 nm and a minimum of 10 localizations per cluster (MinPts = 10), with noise localizations excluded. Cluster diameter was defined as the 95th percentile of all pairwise localization distances within each cluster. Cluster density was calculated from the number of cluster centroids within a manually defined mitochondrial ROI divided by its area. Analysis code is available in the accompanying GitHub repository.

### Contour-guided TOM20 cluster tracking and motion quantification

To quantify TOM20-cluster dynamics during mitochondrial translation and shape remodeling, we developed a contour-guided tracking algorithm for time-resolved TIMEnet reconstructions (Custom MATLAB code available in GitHub repository). Given an image sequence, the algorithm returns a fitted mitochondrial contour in each frame, TOM20-positive cluster detections, linked cluster trajectories, frame-to-frame contour displacement, and separate speed distributions for the contour and the clusters.

Let *I_t_*(**p**)denote the reconstructed intensity at pixel **p** = (*x*, *y*) in frame *t*. Contours and clusters were obtained from different temporal representations of the same sequence. The contour was extracted from a centered temporal average,

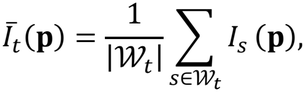

where *W_t_* is the averaging window centered on frame *t* and is shortened at the beginning and end of the sequence. Cluster detection was performed on the unaveraged frame *I_t_*.

For contour extraction, *I̅*_t_ was normalized to 0,1 and convolved with a Gaussian kernel *G_σe_* The envelope threshold was

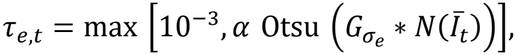

where *N*(⋅)denotes intensity normalization, *σ_e_* is the envelope-smoothing scale, and *α* scales the Otsu threshold. The thresholded mask was morphologically closed with radius *r_e_*, filled, filtered by a minimum area *A_e_*, and reduced to its largest connected component. If the resulting component was smaller than *A_e_*, segmentation was repeated at half the initial threshold. An optional binary mask restricted the analysis to the selected mitochondrion.

For the tubular mitochondria analyzed here, the envelope was closed and filled again before contour fitting. Boundary segments within a margin *b* of the image edge were removed because they arose from cropping. Up to the two longest remaining boundary runs were retained as the visible mitochondrial walls. If no open wall was recovered, the longest boundary run of the envelope was used. Each wall was resampled at uniform arc-length positions, and its coordinates *x*(*s*) and *y*(*s*) were fitted independently by robust locally weighted regression using a window of *w_c_* contour points. The fitted endpoints were returned to the corresponding raw boundary positions, with the correction tapered over neighboring points.

TOM20-positive clusters were detected within the mitochondrial envelope. Each raw frame was normalized, smoothed with a Gaussian kernel *G_σc_*, and background-corrected by morphological opening:

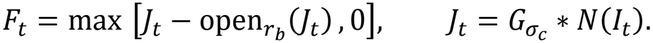

The cluster threshold was

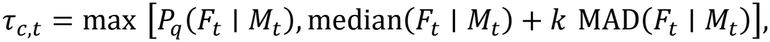

where *M_t_* is the mitochondrial envelope, *P_q_* is the *q*th percentile, *k* is the MAD multiplier, *r_b_* is the background-opening radius, and MAD is the unscaled median absolute deviation. After binary closing, connected components with areas between *A*_min_ and *A*_max_ were retained. Each connected component was treated as one TOM20-positive cluster; touching components were not further deblended. Its position was the intensity-weighted centroid

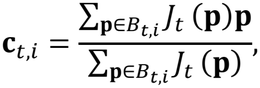

where *B_t_*_,*i*_ is component *i* in frame *t*. The geometric centroid was used if the weighted centroid was undefined. Detection was restricted to *M_t_* but did not impose an additional distance-to-contour criterion.

Apparent local contour displacement was estimated between consecutive frames. For each contour point **a***_t_*_,*k*_, the nearest point in the next frame was identified and accepted when its displacement did not exceed *d_e_*:

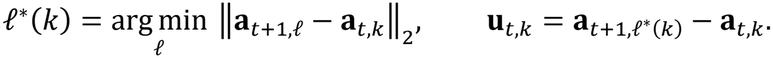

Here, *d_e_* is the maximum accepted contour-point displacement. The displacement field at any image position was assigned from the nearest accepted contour point. This nearest-contour extension was used for prediction and was interpreted as apparent geometric contour displacement rather than material membrane flow.

For a track observed in frame *t* − 1, its candidate position in frame *t* was predicted as

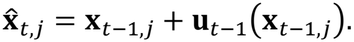

Detection *i* and track *j* were eligible for assignment only when *d_ij_* = ǁ**c***_t_*_,*i*_ – **x̂***_t,j_*ǁ_2_ ≤ *d*_max_. Their assignment cost was

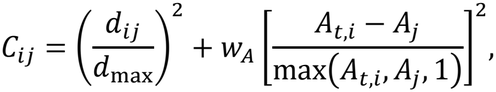

where *A_t_*_,*i*_ is the detection area and *A_j_* is the most recent area of the track, and *w_A_* a small weight on area change. Ineligible pairs were assigned infinite cost. Global one-to-one assignments were obtained with the Hungarian algorithm. Unmatched detections initiated new tracks, and unmatched tracks were retained for at most *g*_max_ frames. After a missed frame, prediction resumed from the last observed position without accumulating contour displacement across the gap. Tracks containing fewer than *L*_min_ detections were discarded. The cost contained no separate velocity- or direction-consistency term.

Cluster speed was calculated only from consecutive detections. For track *j*, the reported value was the mean of its observed step speeds,

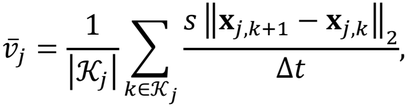

where *K_j_* contains consecutive-frame steps, *s* is the spatial calibration in nm per pixel, and Δ*t* is the interval between reconstructed frames. The cluster-speed distribution therefore contains one value per retained track. Contour speed for frame pair (*t*, *t* + 1) was

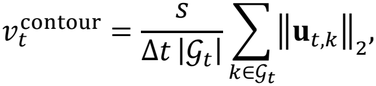

where *G_t_* is the set of accepted contour correspondences. The contour-speed distribution contains one value per frame pair. Medians were calculated across tracks for cluster speed and across frame pairs for contour speed. A contour-relative residual, Δ**x***_t_*_,*j*_ − **u***_t_*(**x***_t_*_,*j*_), was retained as a separate diagnostic quantity.

---

**Extended Data Fig. 1.**
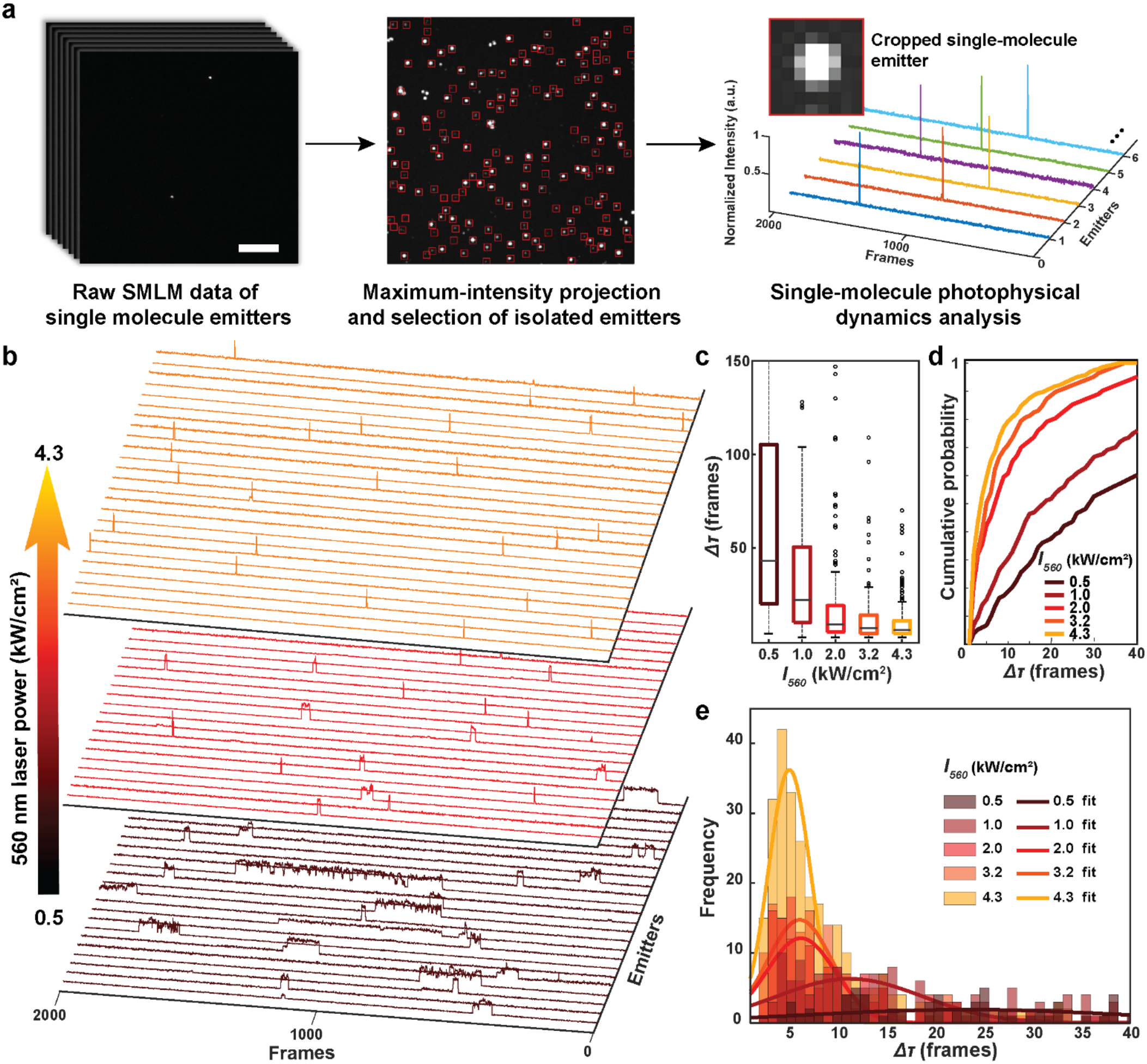
Single molecule analysis of PA-JF_549_ emission photophysical temporal structures. a. Workflow for extracting fluorescence intensity–time traces from image sequences of isolated single-molecule emitters. Emitters were identified from maximum-intensity projections and individually cropped for analysis of their photoswitching dynamics. b. Representative fluorescence intensity–time traces of single PA-JF_549_ molecules acquired at 560-nm excitation intensities of 0.5, 2.0 and 4.3 kW cm^-2^. 25 representative molecules are shown for each condition to illustrate the distribution of ON-state durations (*Δτ*). c. Distribution of *Δτ* as a function of 560-nm excitation intensity (*I_560_*). ON-state durations decreased with increasing excitation intensity, with mean ± s.d. values of 43 ± 60 frames at 0.5 kW cm^-2^ (n = 133 individual molecules), 22 ± 35 frames at 1.0 kW cm^-2^ (n = 207), 9 ± 15 frames at 2.0 kW cm^-2^ (n = 163), 7 ± 12 frames at 3.2 kW cm^-2^ (n = 165) and 6 ± 5 frames at 4.3 kW cm^-2^ (n = 280). d. Cumulative distributions of *Δτ* at the indicated excitation intensities e. Distributions of ON-state durations at the indicated excitation intensities and corresponding fitted curves. Scale bar: 5 μm (**a**).

**Extended Data Fig. 2.**
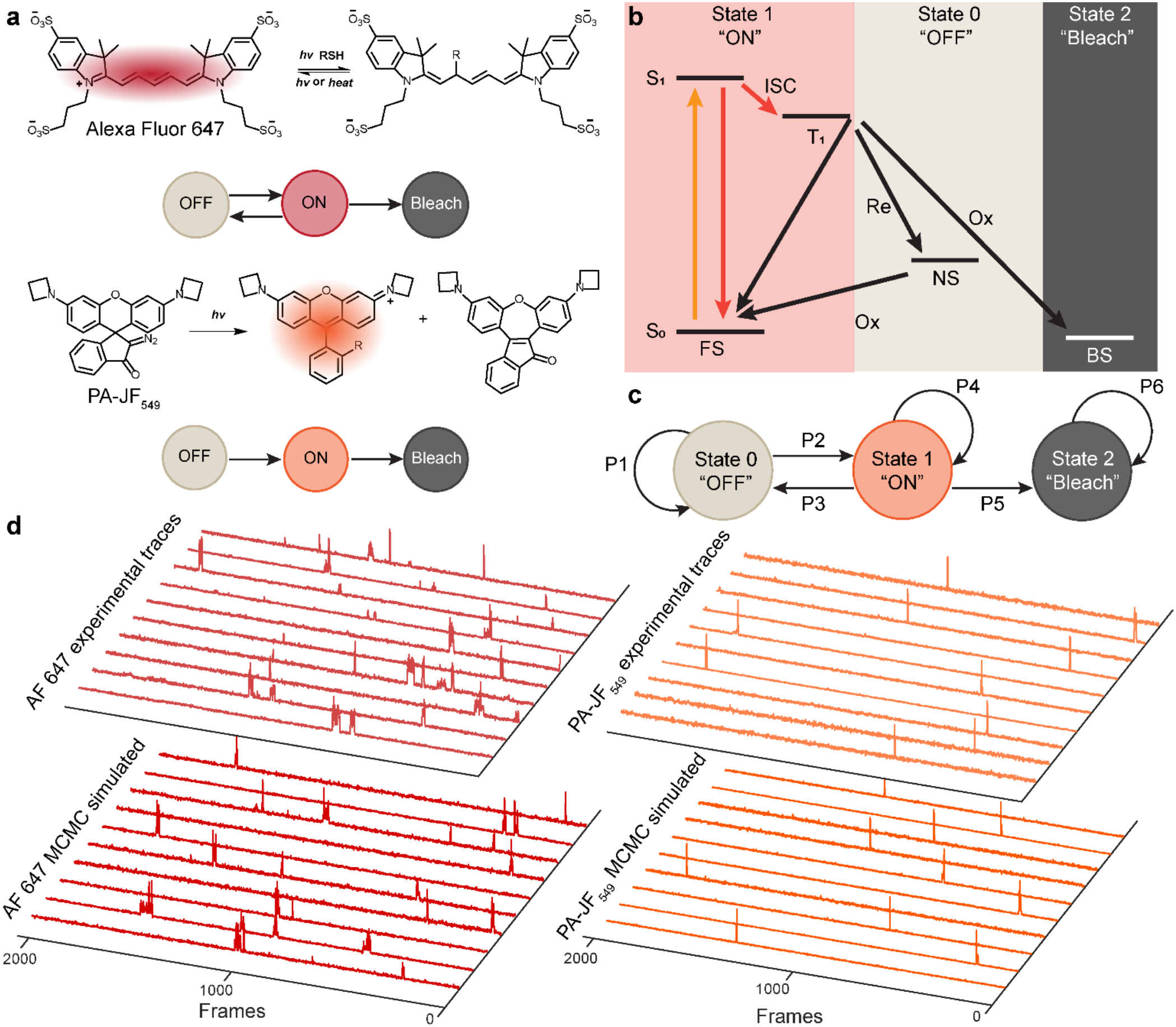
Markov-chain modeling reproduces the single-molecule photophysical temporal dynamics of Alexa Fluor 647 and PA-JF_549_. **a**, Schematic photoswitching pathways of Alexa Fluor 647 and PA-JF_549_, two representative fluorophores used in SMLM. Alexa Fluor 647 undergoes reversible transitions between dark (OFF) and emissive (ON) states before irreversible photobleaching, whereas PA-JF_549_ is photoactivated from a non-emissive state to an emissive state followed by photobleaching. **b**, Simplified photophysical scheme underlying the three-state representation. The emissive state (state 1, ON), non-emissive state (state 0, OFF) and irreversible bleached state (state 2) capture the major fluorescence-state transitions relevant to single-molecule image sequences. **c**, Three-state Markov-chain model used to describe molecular photoswitching. P1-P6 denote the probabilities of remaining within or transitioning between the OFF, ON and bleached states at each frame. **d**, Representative experimental single-molecule intensity–time traces and trajectories simulated using Markov-chain parameters estimated by Markov chain Monte Carlo (MCMC) for Alexa Fluor 647 and PA-JF_549_. The simulated trajectories reproduce the characteristic ON–OFF switching behavior and temporal statistics observed experimentally.

**Extended Data Fig. 3.**
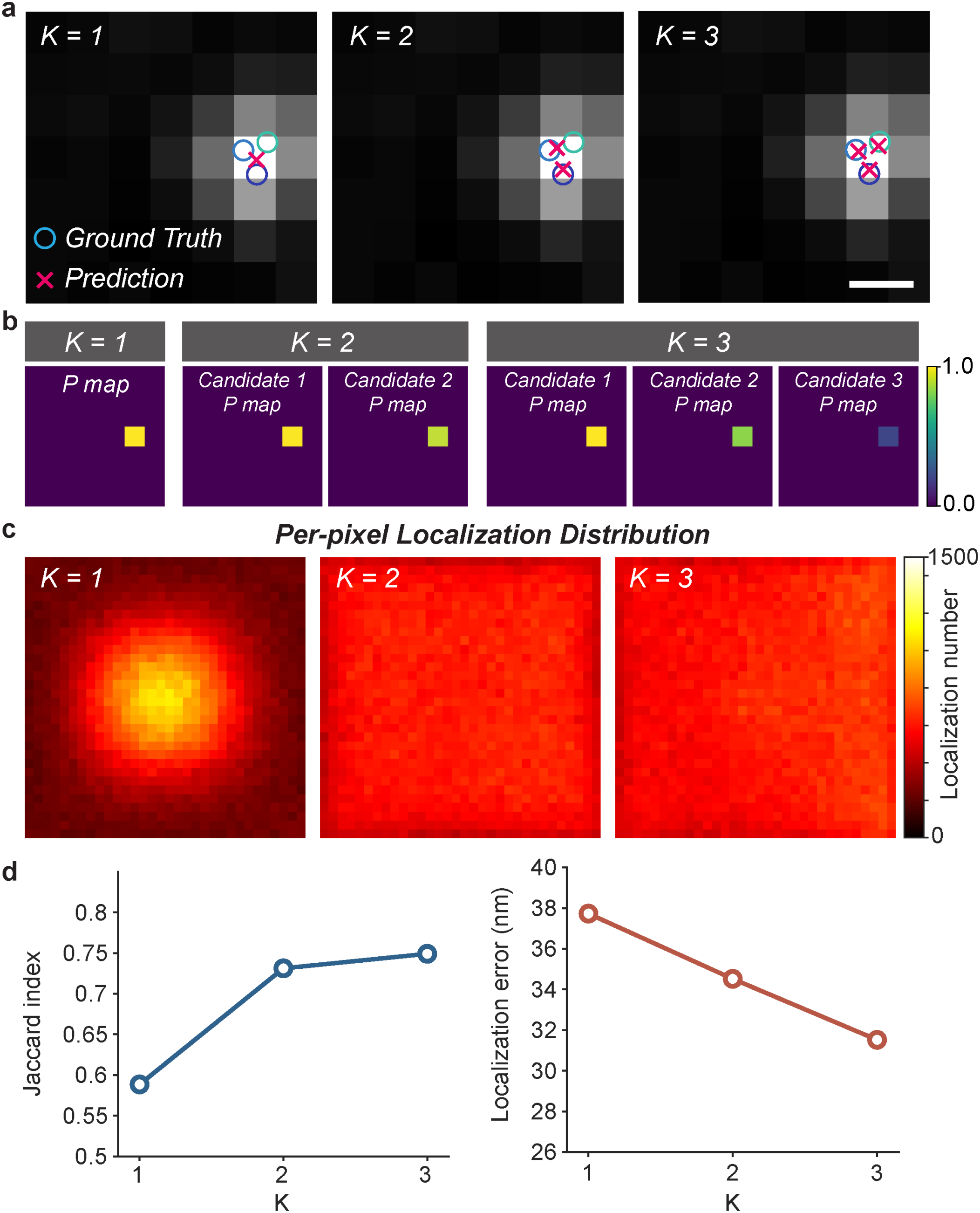
Multi-candidate output improves localization of multiple emitters within a single camera pixel. **a**, Representative localization results from TIMEnet models trained with *K=1*, *2* or *3* candidate outputs, evaluated on simulated data containing three emitters within the same camera pixel. With *K=1*, multiple emitters collapsed into a single prediction biased toward the pixel center, whereas *K=2* and *K=3* resolve multiple spatially distinct emitters, with *K=3* providing improved recovery of the additional emitter. **b**, Corresponding candidate probability maps. Models with *K>1* output multiple candidate maps per pixel, with each probability map estimating the presence of an additional emitter candidate. **c**, Per-pixel localization distributions under dense same-pixel overlap. The *K=1* model shows pronounced enrichment near the pixel center, introducing subpixel localization bias and corresponding grid-pattern artifacts, whereas the *K=2* and *K=3* models produce substantially more uniform subpixel distributions. **d**, Comparison of detection and localization performance among TIMEnet models with *K=1*, *K=2* and *K=3*. Left, Jaccard index; right, localization error. The *K=2* model shows a substantial improvement in detection performance over *K=1*, whereas *K=3* provides only a modest additional gain. Localization error decreased progressively from *K=1* to *K=3*. Because all three emitters are confined within a single camera pixel, even incorrect *K=1* predictions remain spatially close to the ground-truth positions, making localization error less sensitive. Scale bar: 200 nm (**a**).

**Extended Data Fig. 4.**
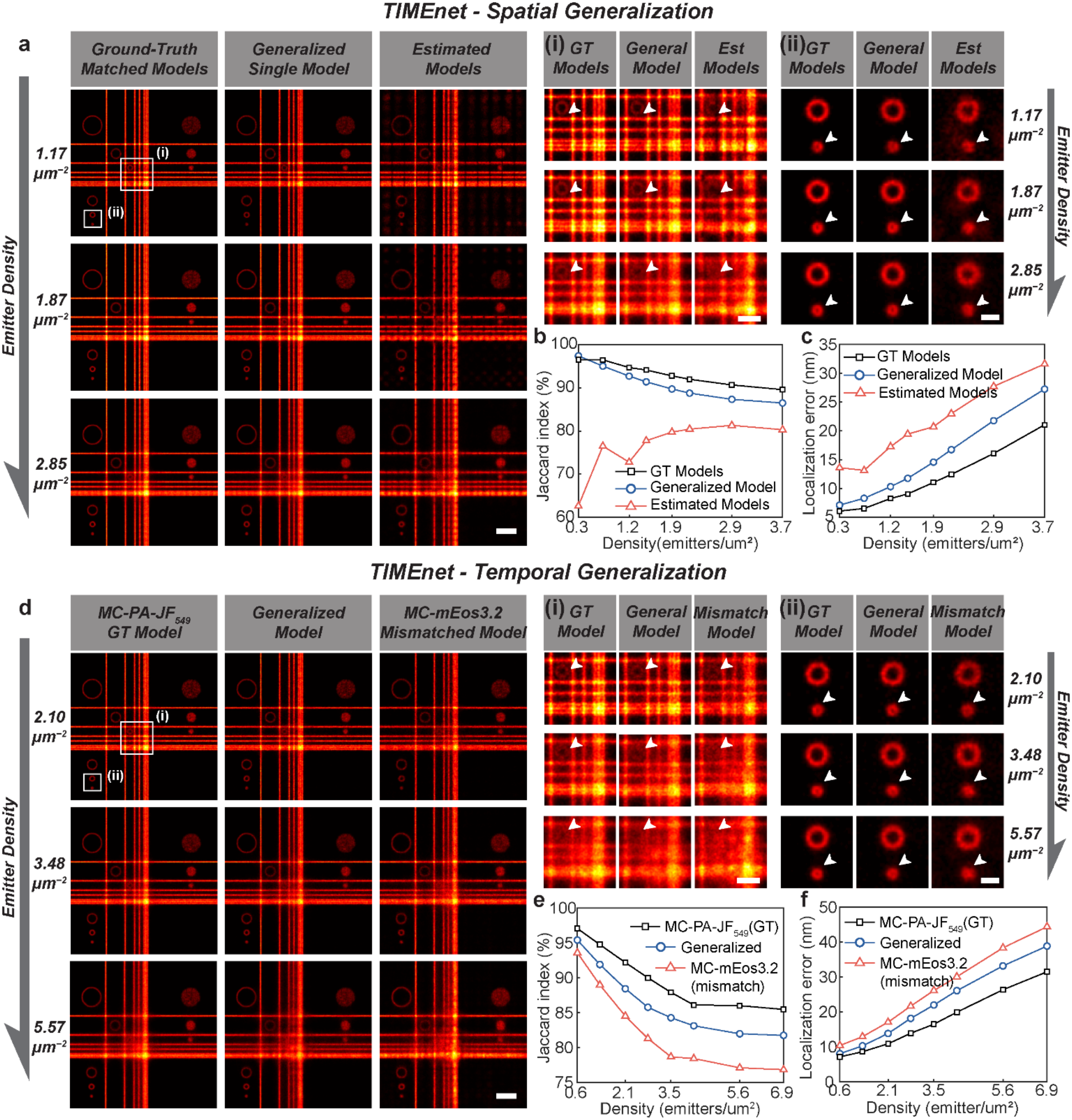
TIMEnet generalizes across spatial and temporal variations in single-molecule emission. **a–c, Spatial generalization. a,** Representative reconstructions of patterned simulations at increasing emitter densities using ground-truth-matched models, a single generalized model and dataset-specific models trained from parameters estimated by SMAP. Enlarged regions (**i)** and (**ii)** show representative structural features. **b, c,** Jaccard index (**b**) and localization error (**c**) across emitter densities. The generalized model remained close to the ground-truth-matched models and outperformed models trained using estimated spatial parameters. **d–f, Temporal generalization. d,** Representative reconstructions of PA-JF_549_-based simulations at increasing emitter densities using a temporally matched MC–PA-JF_549_ model, the generalized model and a mismatched MC–mEos3.2 model. **e, f,** Jaccard index (**e**) and localization error (**f**) across emitter densities. The generalized model approached the matched model and consistently outperformed the temporally mismatched model. Arrowheads indicate representative fine structural features used to compare reconstruction fidelity among models. Detailed simulation and training designs are described in **Supplementary Note 5**. Scale bars: 200 nm (**a, d**), 100 nm (**a(i)**, **d(i)**), 50 nm (**a(ii), d(ii)**).

**Extended Data Fig. 5.**
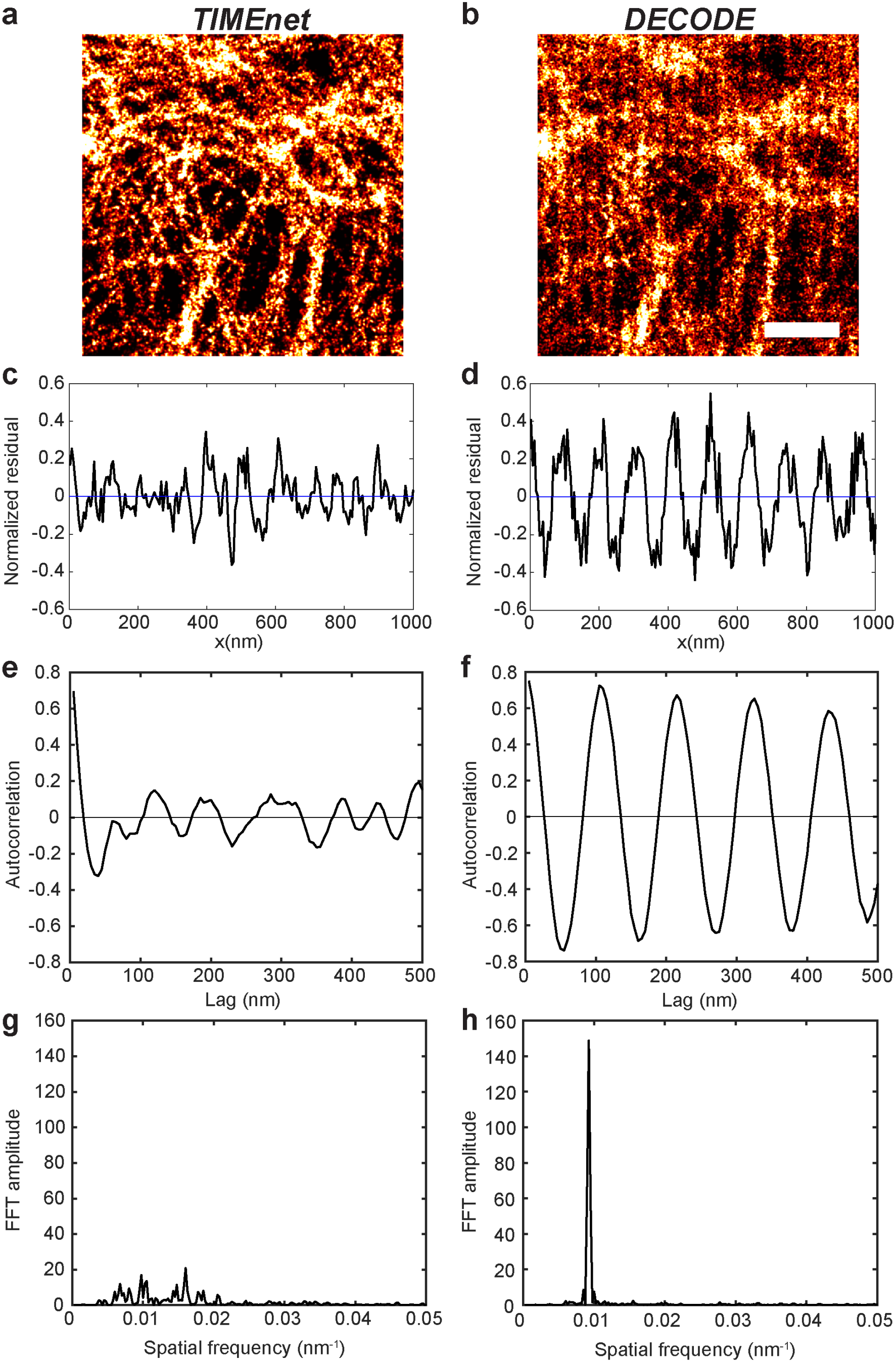
Analysis of periodic localization artifacts in TIMEnet and DECODE reconstructions of actin. **a, b,** TIMEnet (**a**) and DECODE (**b**) reconstructions of the actin region shown in Fig. 3f**(iii)**. **c, d,** Normalized residuals of the one-dimensional localization-density projections along the x axis for TIMEnet (**c**) and DECODE (**d**), respectively. **e, f,** Autocorrelation functions of the corresponding residual profiles, showing weak, non-periodic correlations for TIMEnet (**e**) and pronounced periodic oscillations for DECODE (**f**). **g, h,** Fourier spectra of the autocorrelation functions in **e** and **f**, respectively. DECODE exhibits a prominent spectral peak corresponding to a spatial period of approximately one camera pixel, whereas no dominant periodic component is observed for TIMEnet. Scale bar: 250 nm (**b**).

**Extended Data Fig. 6.**
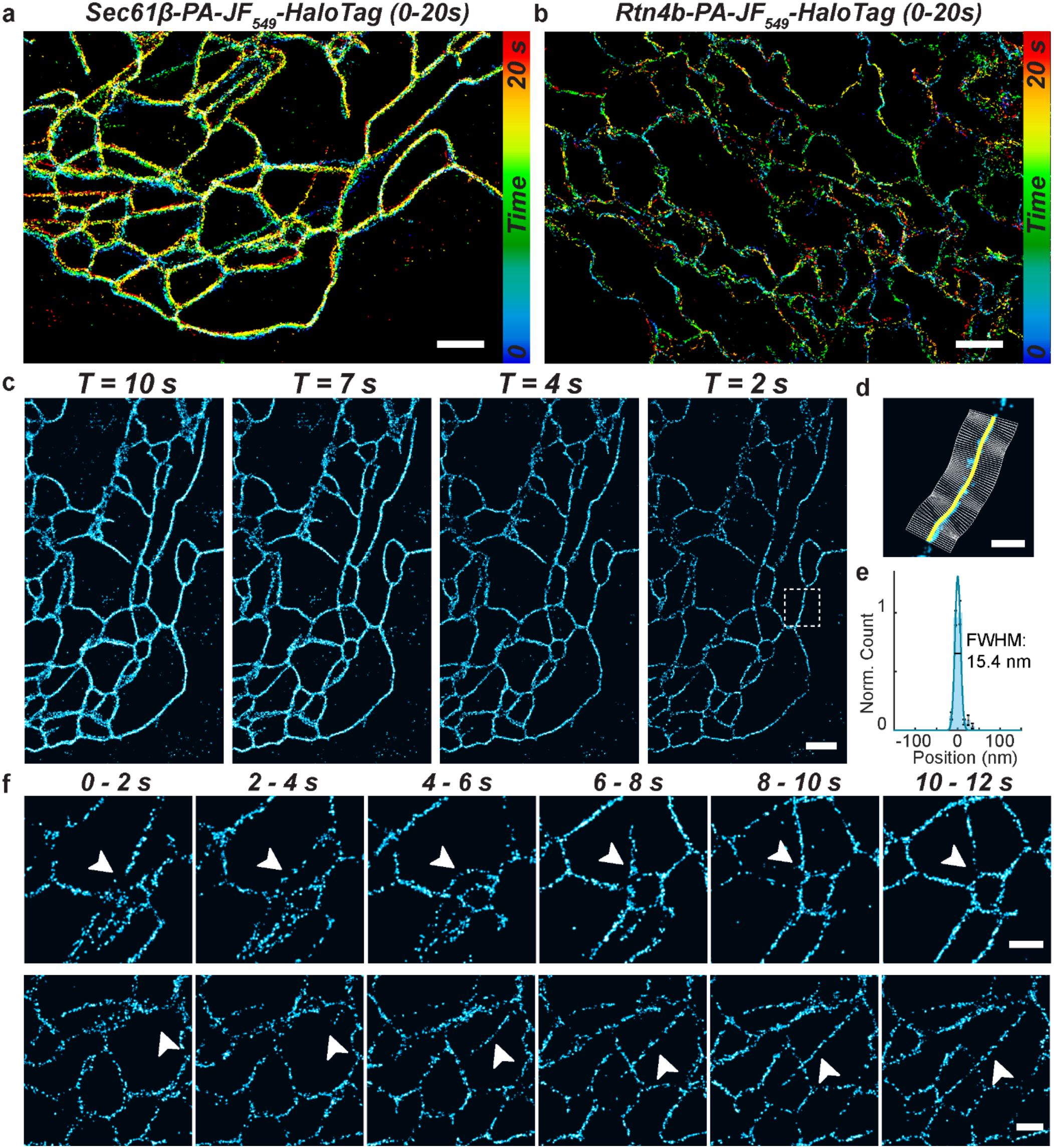
High-density Sec61β live-cell PALM reveals 2-s ER dynamics with TIMEnet. **a**, **b**, Time-color-coded TIMEnet reconstructions of live COS-7 cells expressing Sec61β–HaloTag (**a**) or Rtn4b–HaloTag (**b**) labeled with PA-JF_549_ over a 20-s acquisition. Sec61β exhibits a higher labeling density along the ER network than Rtn4b. **c**, TIMEnet reconstructions of the same Sec61β-labeled ER region using acquisition windows of 10 s (500 frames), 7 s (350 frames), 4 s (200 frames) and 2 s (100 frames). **d**, Enlarged view of the dashed region in **c**. The ER tubule centerline was fitted along the structure (yellow), and transverse line profiles were sampled perpendicular to the fitted trajectory (white). **e**, Averaged cross-sectional localization profile from **d** with Gaussian fitting, yielding an FWHM of 15.4 nm. Localization counts were binned at 10-nm intervals and averaged across profiles. Error bars indicate s.d. The number of analyzed profiles n = 30. **f**, Representative time-lapse images of two Sec61β-labeled ER regions at every 2-s reconstruction interval. Arrowheads highlight representative sites of rapid local remodeling including tubule growth. Scale bars: 1 μm (**a**, **b**, **c**), 200 nm (**d**), 500 nm (**f**).

**Extended Data Fig. 7.**
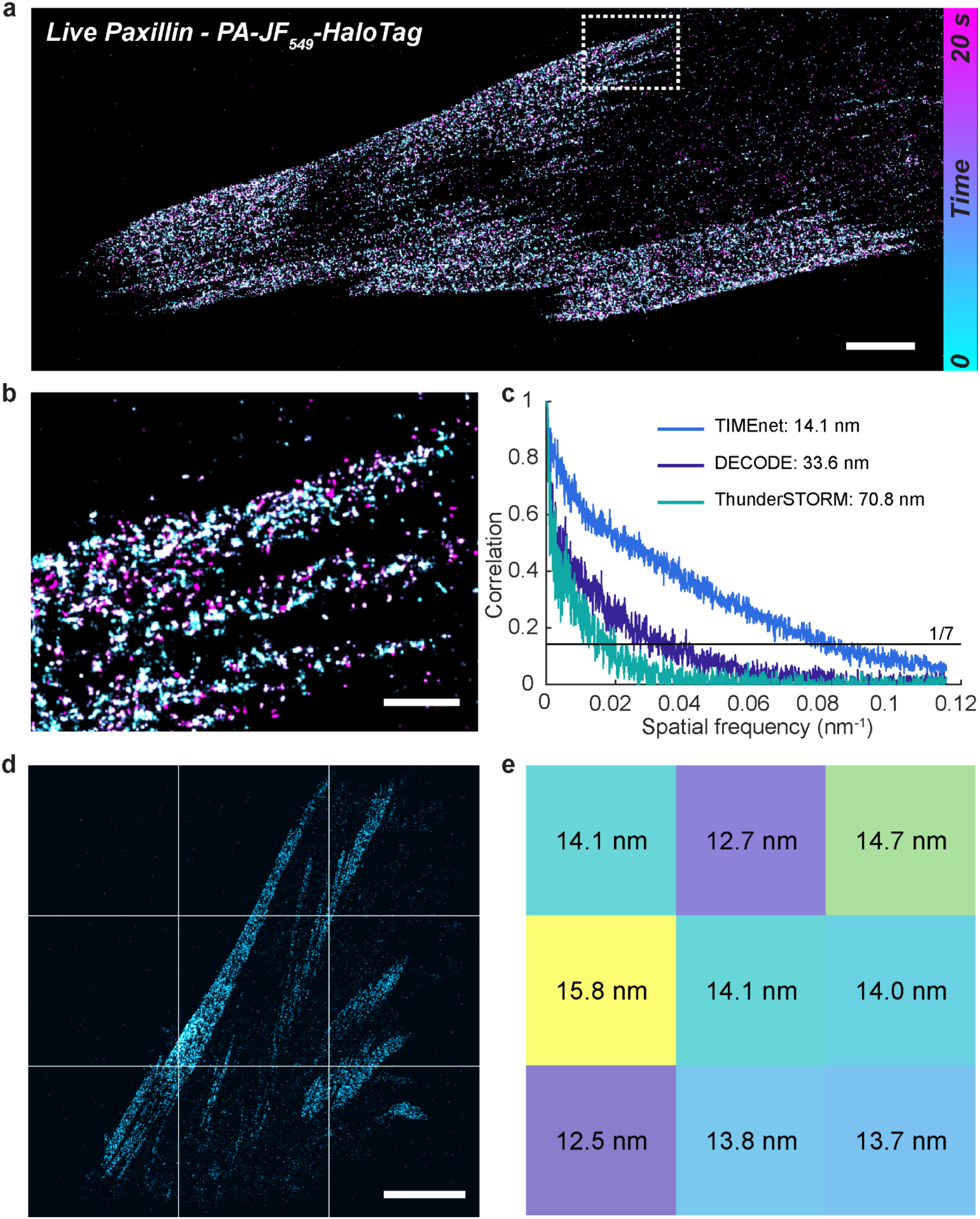
Temporal stability and FRC resolution of live-cell paxillin PALM reconstructions. **a,** TIMEnet reconstruction of paxillin in a live MEF cell labeled with PA-JF_549_–HaloTag over a 20-s acquisition, with localizations color-coded by detection time. **b,** Magnified view of the boxed region in **a**. The time-coded localizations show no apparent directional displacement over 20 s. **c,** FRC curves for TIMEnet, DECODE and ThunderSTORM reconstructions from the same 20-s dataset, with estimated resolutions indicated. **d,** Representative 20-s TIMEnet reconstruction from a second cell, divided into a 3 × 3 grid for local resolution analysis. **e,** FRC resolution measured within each corresponding grid region in **d**; values are given in nanometers. Scale bars: 2 μm (**a**), 500 nm (**b**),5 μm (**d**).

**Extended Data Fig. 8.**
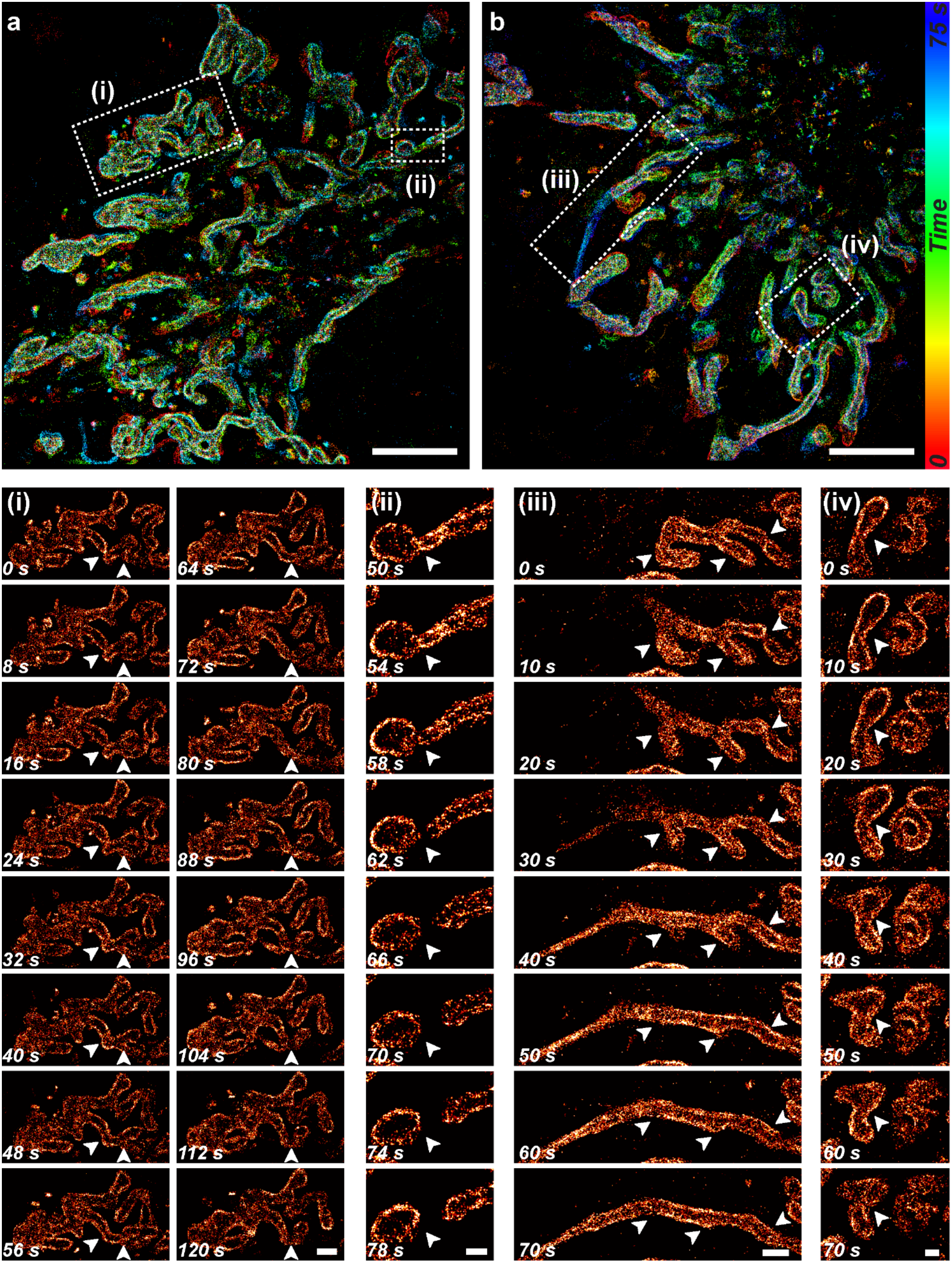
Time-resolved nanoscale dynamics of mitochondria reconstructed by TIMEnet. **a**, **b**, representative live-cell mitochondrial reconstructions from two fields of view, with localizations color-coded according to detection time over 0–75 s. To reduce excessive localization overlap and preserve structural visibility, localizations were grouped into successive 15-s intervals for time-color visualization. Dashed boxes indicate four representative regions (**i–iv**) selected for time-lapse analysis, illustrating dynamic mitochondrial remodeling, including elongation, fission and fusion events. Arrowheads highlight representative sites of structural change. Scale bars: 5 μm (**a, b**), 1μm (**a(i), b(iii)**), 500 nm (**a(ii), b(iv)**).

**Extended Data Fig. 9.**
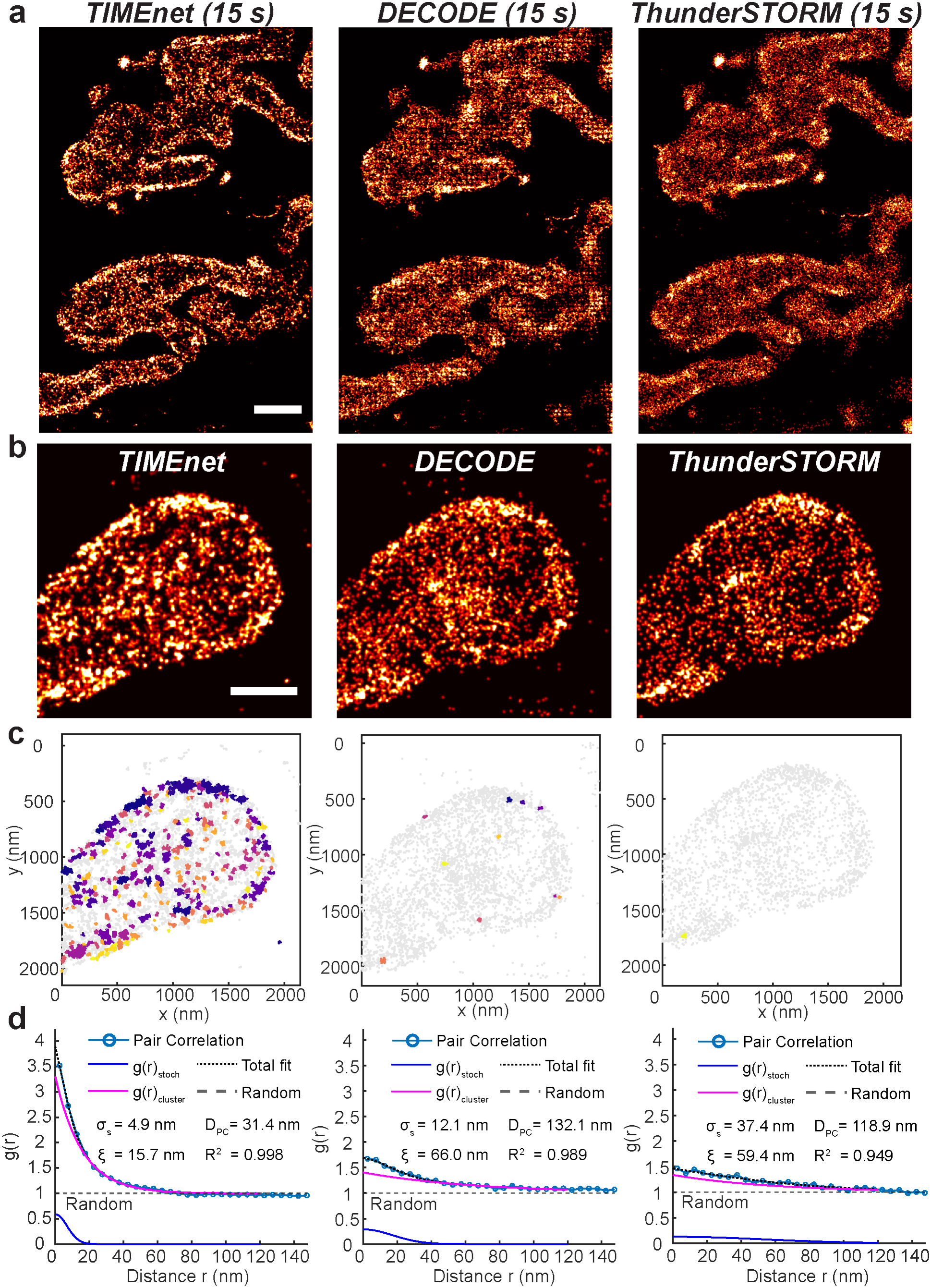
Comparison of TOM20 cluster reconstruction and spatial clustering across localization methods. **a**, Live-cell PALM reconstructions of TOM20 from the same 15-s acquisition using TIMEnet, DECODE and ThunderSTORM. **b**, Magnified views of the same mitochondrial region reconstructed by the three localization methods. **c**, DBSCAN analysis across the three methods of TOM20 localizations in the regions shown in **b**, using ε = 15 nm and minPts = 10. Colors indicate individual detected clusters and unclustered localizations are shown in gray. **d**, Spatial pair-correlation analysis and PC-PALM fitting across the three methods of the corresponding localization datasets within a 1 um^2^ region fully confined to the mitochondrion in **b**. PC-PALM fitting separates the measured *g(r)* into stochastic repeated-localization, *g(r)_stoch_*, and protein-clustering, *g(r)_cluster_*, components. TIMEnet yielded an effective localization uncertainty of σ_s_ = 4.9 nm, clustering correlation length ξ = 15.7 nm and a PCF-derived cluster diameter D_PC_ = 2ξ = 31.4 nm (R^2^ = 0.998); corresponding values were σ_s_ = 12.1 nm, ξ = 66.0 nm and D_PC_ = 132.1 nm for DECODE (R^2^ = 0.989), and σ_s_ = 37.4 nm, ξ = 59.4 nm and D_PC_ = 118.9 nm for ThunderSTORM (R^2^ = 0.949). Scale bars: 1 μm (**a**), 500 nm (**b**).

